# In-line Oblique-plane Microscopy Enabled by Refractive Beam Steering

**DOI:** 10.64898/2026.12.20.775437

**Authors:** Haiyan Huang, Yuanhao Zhang, Zixian Cao, Yankan Huang, Yiyu Jiang, Hanxiao Chen, Zhaomin Zhong, Han Wang, Kaiyan Li, Wenxuan Liang

## Abstract

Swept oblique-plane microscopy (OPM) enables high-speed volumetric fluorescence imaging but typically relies on reflective galvanometric scanners that necessitate folded optical architectures, complicating system integration and miniaturization. Here, we introduce a refractive beam-steering architecture based on a synchronously counter-rotating Risley-prism pair, enabling a straight, coaxial optical train between the primary and secondary objectives. Analytical modeling and ray-tracing simulations reveal that the prism pair produces predominantly one-dimensional angular steering with a quasi-stationary beam pivot, supporting quasi-telecentric oblique-plane scanning and reciprocal fluorescence de-scanning. We implemented this concept in an in-line OPM prototype and established an analytical scan-position calibration to correct the nonlinear relationship between prism rotation and illumination-plane displacement. The system achieved a three-dimensional field of view of approximately 426 μm (*x*) × 741 μm (*y*) × 140 μm (*z*), with near-waist point-spread-function FWHMs of 1.12 μm (*x*) × 0.77 μm (*y*) × 1.96 μm (*z*) and consistent resolution across the scanning range. Biological imaging demonstrations included label-free visualization of three-dimensional microarchitecture in freshly excised, unstained mouse tissues and volumetric imaging of GFP-labeled vasculature in living zebrafish larvae. These results establish refractive beam steering as an alternative to conventional reflective scanning and provide a foundation for compact, integrated, and probe-oriented volumetric imaging systems.

## 1. Introduction

Oblique plane microscopy (OPM) retains the optical sectioning capability and low phototoxicity of light-sheet fluorescence microscopy (also known as selective plane illumination microscopy, SPIM), while relaxing the geometric constraints imposed by orthogonally arranged illumination and detection objectives, thereby providing a powerful framework for volumetric imaging [1]. Subsequent swept OPM implementations, exemplified by SCAPE microscopy [2, 3], introduced beam scanning and descanned detection, reminiscent of (dual-axis) confocal microscopy [4, 5], to achieve rapid volumetric acquisition without translating the primary objective or the specimen. The combination of open sample space and volumetric imaging without mechanical translation has made swept (or scanning) OPM well suited to rapid 3D imaging of living organisms *in vivo* and high-throughput interrogation of large cleared tissues [6-15], with applications spanning neuroscience, developmental biology, organoids, clinical imaging, and omics-related fields [16-22].

Despite variations in optical implementation, swept OPM/SCAPE embodiments hitherto reported commonly opt for a single- or multi-galvo mirror-based scanner positioned conjugate to the rear focal plane of the primary objective, forming a telecentric scan geometry and maintaining a constant tilting angle of the oblique plane out of the primary objective. Epi-fluorescence collected by the primary objective bounces again off the galvanometer mirror and gets de-scanned, thereby forming a stationary intermediate oblique image in the focal region of the secondary objective (O2). The reflective nature of these scanners, however, necessitates folded optical layouts, which can complicate optomechanical integration in applications requiring constrained or elongated imaging geometry. For example, to extend the advantages of the swept OPM/SCAPE geometry towards 3D histological imaging *in situ* for intra-operative tumor margin delineation or biopsy resection guidance, clinicians would generally favor a slim, linearized handheld probe form [23-25]. Notably, Shin et al. demonstrated oblique-plane volumetric imaging using a tilting, plane-parallel glass window that produces lateral beam displacement, which is relayed into translation of the oblique illumination plane while simultaneously de-scanning the returning fluorescence [26]. Unlike pupil-conjugated angular steering, however, this approach relies on beam translation and may introduce incidence-angle-dependent displacement and associated aberrations when applied to a finite bundle of imaging rays.

An alternative refractive scanning paradigm is angular beam steering using a Risley-prism pair, typically comprising two coaxially arranged wedge prisms whose relative rotational orientations determine the outgoing beam direction. Risley-prism scanners have been extensively investigated for beam positioning, tracking, and various imaging applications [27]. Their use has also been demonstrated in point-scanning confocal reflectance microscopy and line-scan thermal imaging [28, 29]. However, extending refractive beam steering to swept OPM involves additional optical requirements beyond the generation of a prescribed scanning trajectory. Specifically, the scanner must provide predominantly one-dimensional, tilt-invariant sweeping of an oblique illumination plane while simultaneously de-scanning fluorescence emitted from the entire plane to form a stationary intermediate image. Achieving these coupled scanning and de-scanning operations further requires appropriate pupil conjugation and sufficiently low scan-dependent aberrations to preserve 3D imaging performance.

Here, we introduce a refractive scan–descan architecture for swept OPM imaging based on a synchronously counter-rotating Risley-prism pair. We establish the optical principles underlying its integration into a swept OPM/SCAPE system, showing that the counter-rotating prisms produce predominantly one-dimensional angular steering and exhibit a quasi-stationary beam-pivoting plane suitable for pupil-conjugated scanning. These properties enable an in-line optical arrangement between the primary and secondary objectives while retaining the fundamental scan–descan operation of conventional reflective swept OPM. Through analytical modeling, ray-tracing simulations, and experimental characterization, we investigate the scanning geometry, optical performance, and associated limitations of the refractive architecture. We further demonstrate calibrated volumetric imaging with subcellular three-dimensional resolution in biological specimens. Together, these results establish refractive beam steering as an alternative optical design strategy for swept OPM and provide a foundation for future implementations requiring more flexible optomechanical layouts.

## 2. Results

Scanning an oblique illumination plane, analogous to scanning a point focus in confocal or multi-photon microscopy [30, 31] or a line focus in optical coherence tomography [23, 32, 33], can generally be accomplished through either angular deflection of a typically collimated beam in a Fourier-conjugated plane or lateral translation of a conjugate point, line, or plane. Conventional swept OPM/SCAPE systems employ reflective beam steering, resulting in folded optical architecture (Fig. 1A(i)). Miniaturized MediSCAPE introduces an additional fold mirror, creating a twice-folded optical path that allows O1 and O2 to be arranged in an overall in-line configuration (Fig. 1A(ii)). In contrast, refractive beam steering provides angular deflection through transmissive optics, allowing the main optical train between the primary and secondary objectives (O1 and O2) to remain coaxial and free of optical path folding (Fig. 1A(iii)).

**Figure 1.**
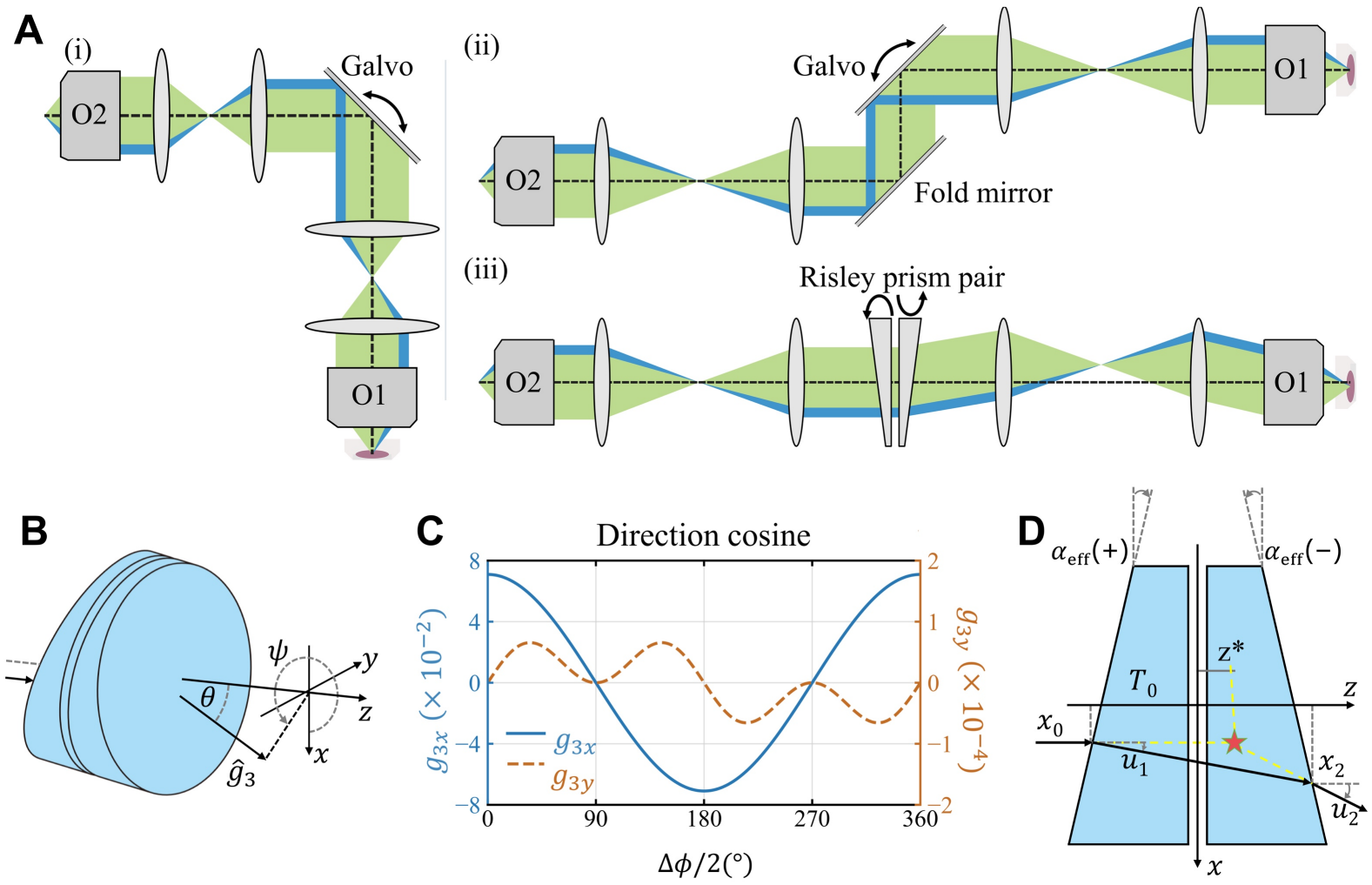
Optical architecture and beam-steering principles of Risley-prism-based in-line swept OPM/SCAPE systems. (A) Comparison of optical architectures: (i) conventional galvo-based OPM/SCAPE with a folded optical path; (ii) miniaturized MediSCAPE employing a fold mirror and a galvanometric scanner to achieve an overall in-line arrangement through a twice-folded optical path; and (iii) the proposed Risley-prism-based OPM featuring a straight, coaxial in-line optical path without folding. (B) Perspective view of the Risley prism pair, defining the coordinate system and the polar angle *θ* and azimuthal angle *ψ* of the outgoing beam. (C) Calculated output direction cosines (*g*_3*x*_ and *g*_3*y*_) as functions of the individual prism rotation angle (Δ*φ*/2) during synchronous counter-rotation, demonstrating predominantly one-dimensional beam steering. (D) Ray-tracing geometry used for the paraxial derivation of the quasi-stationary pivot point (red star), using the signed effective wedge angles of the counter-rotating prisms.

However, realizing such an in-line architecture for swept OPM requires a refractive scanner capable of producing controlled one-dimensional angular deflection while maintaining appropriate pupil conjugation for oblique-plane scanning and fluorescence de-scanning. Among possible refractive beam-steering mechanisms, we opted for a Risley-prism scanner comprising two coaxially mounted wedge prisms. In its general form, a Risley-prism pair provides two-dimensional angular steering by independently adjusting the azimuthal orientations of its constituent prisms [27]. Here, rather than exploiting its full two-dimensional beam-steering capability, we constrain the two prisms to counter-rotate in synchrony, thereby producing the one-dimensional angular sweep required for oblique plane scanning (Fig. 1C and Supplementary Fig. S3).

### 2.1 One-dimensional beam steering and quasi-stationary pivoting with counter-rotating Risley prisms

We first investigate the beam-steering and pivoting characteristics of a synchronously counter-rotating Risley-prism pair as the optical foundation of the proposed in-line OPM architecture. For two identical prisms with wedge angle *α* and refractive index *n*, counter-rotating by ±Δ*ф*/2, the direction cosines of the outgoing beam, denoted by *ĝ*_3_ = (*g*_3x_, *g*_3y_, *g*_3*z*_), can be derived to vary with the relative orientation angle Δ*ф* between the two constituent prisms as (see Supplementary Note S1):

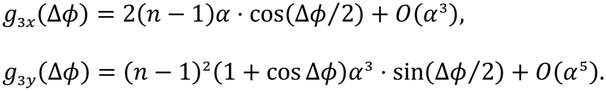

These results reveal that, for a Risley-prism pair counter-rotating in synchrony, the outgoing beam is deflected predominantly within the *xz*-plane ("pitch"), varying approximately cosinusoidally with the individual prism rotation angle Δ*ф*/2, with its leading-order magnitude scaling linearly with the prism wedge angle *α*; the other transverse direction cosine *g*_3*y*_, however, exhibits only higher-order dependence on *α*, with the leading non-zero term scaling as *O*(*α*^3^), yielding negligible “yaw” in the coordinate system of Fig. 1B. Thus, synchronous counter-rotation of a Risley-prism pair produces predominantly one-dimensional angular beam steering with only a small high-order deviation in the orthogonal direction.

Beyond generating the required one-dimensional angular sweep, this refractive scanning mechanism provides two optical properties that are critical for swept OPM/SCAPE imaging, as detailed below.

First, the counter-rotating prism pair produces a quasi-stationary pivot under the first-order (paraxial) approximation. Fig. 1D illustrates the relevant refracting surfaces and ray trajectories. Specifically, for two identical prisms counter-rotating by ±Δ*ф*⁄2 from the initial configuration in Fig. 1B, the effective wedge angle projected onto the scanning plane (i.e., the *xz-*plane) is *α*_eff_ = *α* ⋅ cos(Δ*ф*⁄2). Consider an incident ray parallel to the *z*-axis, with an initial offset (i.e., ray height) *x*_0_ > 0, as required for generating an oblique illumination plane. Paraxial ray tracing gives an exit ray height *x*_2_ and inclination *u*_2_

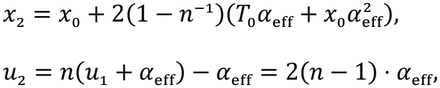

where *u*_1_ is the ray inclination after the first refracting surface and *T*_0_ represents the prism thickness along the center axis (see Supplementary Note S2). The *xz*-trajectory of the outgoing ray can thus be expressed as

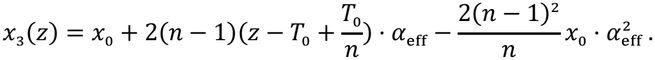

This result indicates that the first-order dependence of *x*_3_(*z*) on the effective wedge angle vanishes at *z*^∗^ = *T*_0_(1 − *n*^−1^), suggesting a quasi-stationary pivot located to the right of the midplane of the prism pair (assuming a negligible inter-prism gap). Moreover, *x*_3_(*z*^∗^) = *x*_0_ + *O*(*α*_eff_^2^), suggesting that the ray height at this quasi-stationary pivot remains approximately equal to the initial ray height, with only higher-order variations. Together, these results establish the existence of a quasi-stationary pivot for a counter-rotating Risley-prism pair, and furthermore, support quasi-telecentric sweeping of the oblique illumination plane by conjugating the pivot plane (i.e., *z* = *z*^∗^) to the back focal plane of O1.

To evaluate the first-order pivot-point prediction, we performed ZEMAX ray tracing using the prism parameters of our experimental system, considering inter-prism air gaps of 0 and 3 mm (Supplementary Note S2). For zero gap, the fitted axial and ray height coordinates of the pivot differed from the theoretical predictions by approximately 7.1 μm and 0.80 μm, respectively. With the practical 3-mm air gap, an approximate pivot persisted: the back-projected rays exhibited a root-mean-square (RMS) ray height residual of 1.55 μm and a maximum absolute residual of 2.39 μm at the fitted pivot plane over the evaluated scanning range (Fig. S5). These results support the first-order prediction for the zero-gap configuration and demonstrate the persistence of quasi-stationary pivoting with the practical inter-prism separation.

Second, as the Risley-prism pair is positioned conjugate to the pupils of O1 and O2, both the illumination beam (with an elliptical Gaussian profile) and the epi-fluorescence ray bundle passing the prisms are approximately collimated. Moreover, the latter approximation remains valid over the imaging depth of interest, which is small relative to the effective focal length of O1. The prisms can therefore perform reciprocal scanning and de-scanning while introducing only modest scan-dependent wavefront distortion (Supplementary Note S3 and Figs. S6 and S7).

In summary, synchronous counter-rotation of a Risley-prism pair yields predominantly one-dimensional angular deflection with a quasi-stationary pivot plane, while permitting reciprocal epi-fluorescence de-scanning with limited additional aberration. These properties enable quasi-telecentric sweeping of the oblique illumination plane and restoration of a stationary intermediate image without folding the main optical axis, establishing the optical basis for the proposed in-line swept OPM/SCAPE architecture described below.

### 2.2 Design and Implementation of the in-line OPM system

Guided by the predominantly one-dimensional beam steering and quasi-stationary pivoting characteristics established above, we implemented the refractive-scanning concept in an in-line OPM system (Fig. 2; see Methods for details).

**Figure 2.**
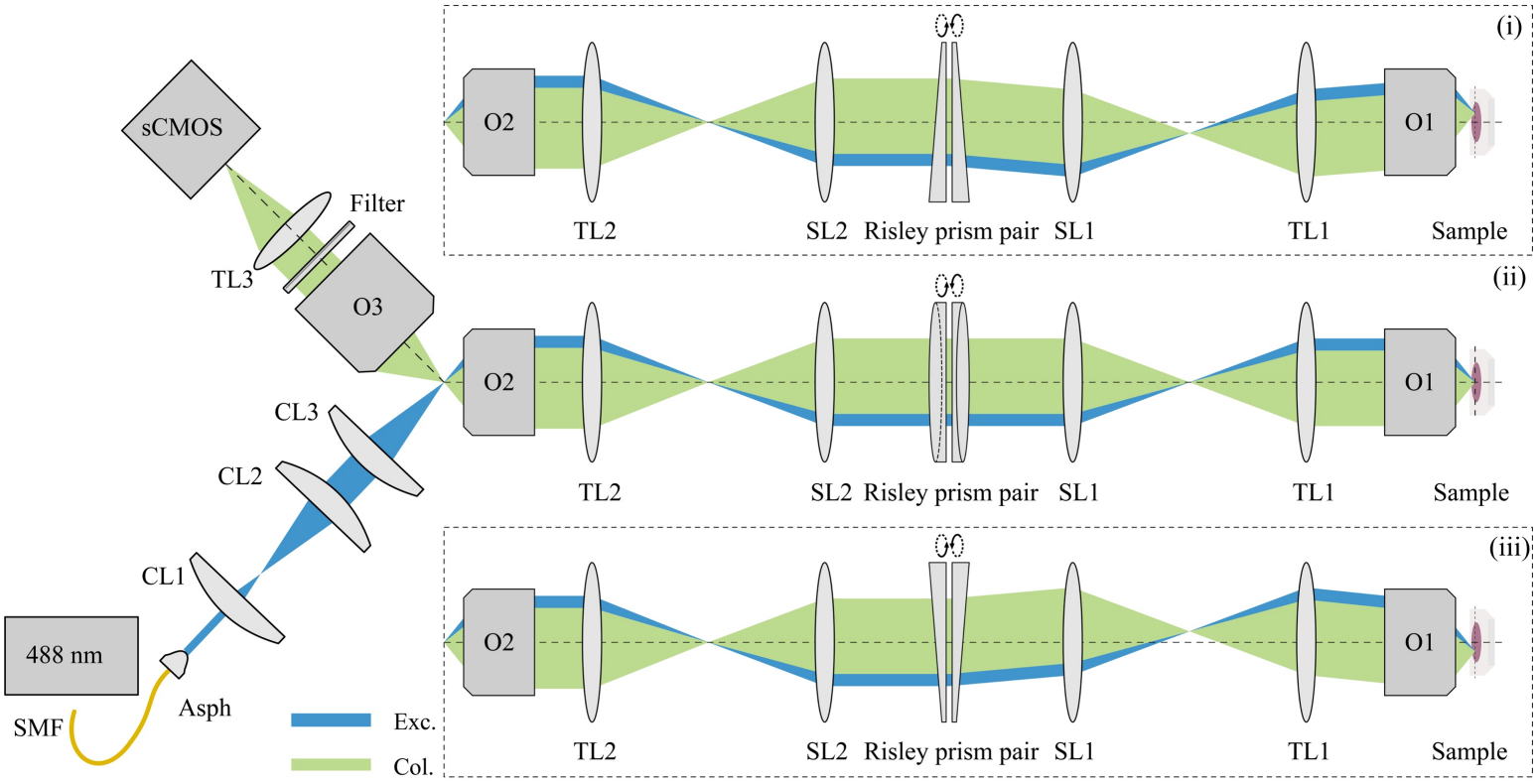
Optical schematic and scan–descan operation of the Risley-prism-based in-line OPM system. A 488 nm excitation beam is shaped by cylindrical lenses CL1–CL3 to form an initial light sheet in the focal region of O2. The sheet is relayed through TL2, SL2, the counter-rotating Risley-prism pair, SL1, and TL1 to O1, producing a scanned oblique illumination plane in the sample. Epi-fluorescence collected by O1 propagates backward through the same optical train and is descanned by the prism pair, forming an approximately stationary oblique intermediate image near O2, which is subsequently re-imaged onto an sCMOS camera by O3 and TL3. Panels (i-iii) show optical paths at three representative scan positions, corresponding to the individual prism rotation angle Δ*ϕ*⁄2 = 0°, 90°, and 180°, respectively. O1–O3, objectives; SL1–SL2, scan lenses; TL1–TL3, tube lenses; CL1–CL3, cylindrical lenses; sCMOS, scientific complementary metal–oxide–semiconductor camera.

Central to the optical architecture is a Risley-prism scanner comprising two identical N-BK7 wedge prisms, each with a wedge angle of α = 3.88°. The two prisms were mounted coaxially with a 3-mm inter-prism air gap. Based on theoretical analysis in Section 2.1 (and Supplementary Note S1), synchronous counter-rotation of the two prisms provides predominantly one-dimensional angular deflection over approximately ±0.071 rad, with negligible deviation in the orthogonal direction.

The effective pivot plane of the Risley-prism scanner was optically conjugated to the rear focal plane of O1 through a 4f-system comprising scan lens SL1 and tube lens TL1. The relay optics was selected to provide sufficient access to the rear focal plane of O1, which lies 19.1 mm inside the objective housing shoulder, while maintaining adequate clear aperture to minimize beam clipping, particularly for rays originating from peripheral field positions. Specifically, TL1 was a 75-mm-EFL achromatic doublet, and SL1 was constructed as a Plössl-type lens consisting of two identical 150-mm-EFL achromatic doublets, yielding an EFL of ∼75 mm. The resulting 1:1 relay transfers the ±0.071-rad angular deflection generated by the Risley-prism scanner to the rear focal plane of O1 without angular magnification. Given the 3.0-mm EFL of O1, the theoretical sample-space oblique plane sweeping range is approximately ±0.071 × 3.0 = ±0.213 mm.

On the opposite side of the Risley-prism scanner, its effective pivot plane was similarly conjugated to the rear focal plane of O2 through a second 4f-relay comprising SL2 and TL2. Since O1 and O2 were selected such that their EFL ratio satisfies EFL_O2_/EFL_O1_ = n_1_/n_2_ = 4/3, the remote-focusing condition prescribes an overall lateral magnification of unity for the concatenated TL1-SL1 and SL2-TL2 relays, i.e., *f*_SL1_/*f*_TL1_ × *f*_TL2_/*f*_SL2_ = 1.0 [34]. Accordingly, the SL2-TL2 relay was constructed as the mirror counterpart of the SL1-TL1 relay, resulting in a symmetric optical train about the Risley-prism scanner. Besides satisfying the required relay magnification, such symmetric configuration facilitates aberration control in the scan and descan paths.

Illumination was introduced from the intermediate-image space, preserving the in-line arrangement of the main O1-to-O2 optical train. An initial light sheet, with an illumination NA of ∼0.06 in air, was generated using a cylindrical lens assembly (CL1-CL3; see Methods), with the sheet waist positioned at O2’s focal point and the sheet plane tilted by ∼37° relative to O2’s optical axis. This initial light sheet was relayed to the sample space of O1, resulting in an equally tilted oblique illumination plane with an NA of ∼0.08 in water, a Gaussian waist radius of ∼2.0 μm (intensity FWHM ∼2.3 μm), and a Rayleigh range of ∼34 μm (confocal parameter ∼68 μm) in water [35].

Epi-fluorescence emitted from the illuminated plane was collected by O1 and propagated backward through the same optical train. Owing to optical reciprocity, the counter-rotating prisms de-scanned the fluorescence while scanning the illumination beam, thereby restoring a stationary oblique intermediate image in the focal region of O2. This intermediate image, coincident with the initial illumination plane, was subsequently re-imaged by the tertiary objective (O3) and tube lens TL3 onto an sCMOS camera for detection (Fig. 2; see Methods for component specifications and acquisition details).

### 2.3 Scan calibration and PSF characterization

Unlike the approximately linear angle-voltage relationship of galvanometric scanning, angular deflection by the counter-rotating Risley-prism pair varies approximately sinusoidally with prism rotation angle. Consequently, synchronizing camera acquisition with uniform motor-angle increments produces oblique *yz’*-images that are nonuniformly spaced in the sample space. Accurate volumetric reconstruction therefore requires calibration of the scan position.

We first evaluated whether the analytical beam-steering model (Eq. S1) could accurately predict the scan trajectory of the implemented system. Using the experimental parameters, including the wedge angle and refractive index of the prism pair as well as the EFLs of O1 and the relay optics, we analytically calculated the sample-space displacement of the oblique illumination plane as a function of the rotation angle Δ*ф*⁄2 of prism #2. We then independently modeled the complete optical system using ZEMAX ray tracing and extracted the corresponding illumination-plane positions over the same angular range. The analytical and ZEMAX-predicted scan trajectories agreed closely, with a root-mean-square (RMS) positional difference of approximately 3.36 μm across 37 scan positions spanning individual-prism rotation angles of 0°–180° (Supplementary Note S4 and Fig. S8).

This close agreement indicates that the analytical model adequately describes the nonlinear scan trajectory and can therefore provide the coordinate mapping for volumetric reconstruction. Each acquired *yz′*-frame was assigned its physical *x*-coordinate according to the analytical model. The resulting frame stack was first interpolated along the scanning dimension onto a uniformly spaced *x*-grid (typically with an interval of 0.30 µm) and then affine-transformed onto a Cartesian grid to correct the geometric skew. We experimentally assessed this scan calibration and resampling procedure by imaging 300-nm fluorescent beads embedded in 1% agarose. Without scan-coordinate correction (i.e., assuming a linear relationship between scan displacement and prism rotation angle), the reconstructed bead volume exhibited pronounced nonlinear stretching near the extremes of the scanning range, corresponding to prism rotation angles approaching 0° or 180° (Supplementary Fig. S9). Applying the theoretically derived coordinate mapping restored the correct spatial geometry, yielding well-defined 3D bead profiles (Fig. 3).

**Figure 3.**
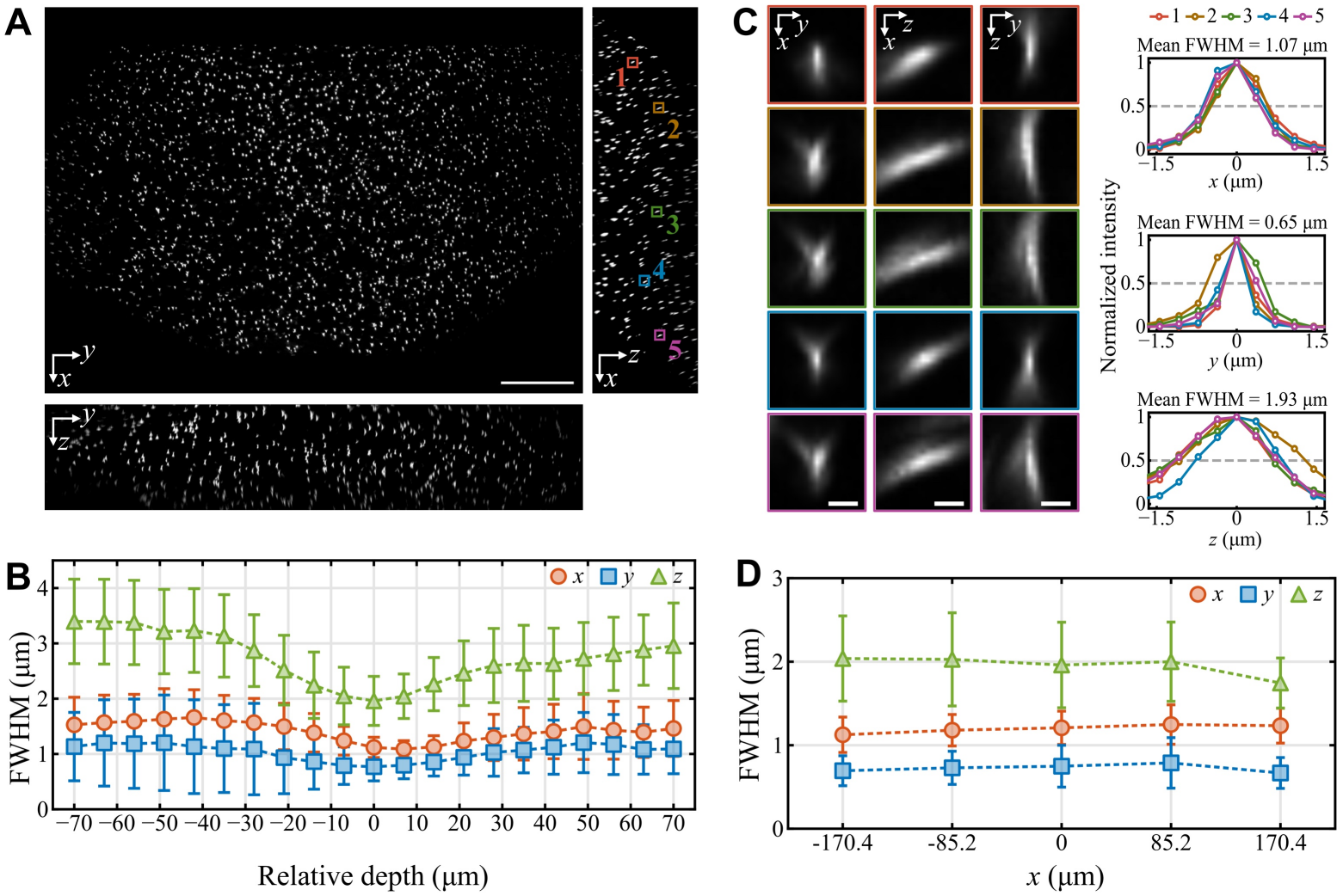
Depth- and scan-dependent PSF characterization of the refractive-scanning OPM system. (A) Orthogonal maximum-intensity projections of 300-nm fluorescent beads embedded in 1% agarose. Each projection was generated over an approximately 7.22-μm-thick slab centering about O1’s focal point. Scale bar: 100 μm. (B) Depth-dependent FWHM statistics along the *x*-, *y*- and *z*-axes, measured across 21 depth groups spaced 7 μm apart (≥261 beads per group). (C) Orthogonal cross-sections (left) and peak-normalized intensity profiles (right) of five representative beads selected at different scan positions, identified by the colored markers in the *xz*-projection in (A). Profiles are centered at the bead intensity maxima, with mean FWHMs indicated above the plots. Scale bars: 2 μm. (D) Regional FWHM statistics across five 85.2-μm-wide scan regions, measured from beads located within ±3.61 μm of the light-sheet waist (*n =* 163, 175, 162, 150, and 106, respectively). Horizontal coordinates indicate region centers relative to the scan midpoint. In (B) and (D), symbols and error bars represent mean ± standard deviation. FWHMs were measured from background-subtracted intensity profiles as described in Methods.

We then characterized the three-dimensional field of view (FOV) and spatial resolution using the calibrated and skew-corrected bead data. Maximum-intensity projections (MIPs) along all three axes (Fig. 3A) revealed an effective FOV of approximately 426 μm (*x*) × 741 μm (*y*) × 140 μm (*z*). The *xy-*MIP exhibits asymmetric vignetting along the *y-*axis at the two limiting scan positions, attributable to off-axis incidence of the illumination beam at O1’s back aperture and the resulting asymmetric beam clipping during scanning. The spatial resolution was quantified by measuring the FWHMs of bead intensity profiles along the *x*-, *y-* and z-axes (Fig. 3B), yielding FWHMs of approximately 0.77 ± 0.26 μm (*y*), 1.12 ± 0.18 μm (*x*), and 1.96 ± 0.44 μm (*z*) near the light-sheet waist (approximately coincident with O1’s focal plane). For beads located farther away from O1’s focal plane, the measured *y*-axis FWHMs remained relatively constant, whereas the *x-* and *z-*axis FWHMs gradually increased, consistent with the depth-dependent broadening of the Gaussian light sheet [36]. Additional orthogonal MIPs and normalized intensity profiles of representative beads at different depths are provided in Supplementary Fig. S10.

We further investigated the uniformity of spatial resolution along the scanning direction (*x-*axis), particularly in view of the refractive scanning mechanism. Cross-sections of five representative beads selected from different scan positions exhibited comparable 3D PSF profiles across the entire *x-*axis FOV (Fig. 3C). To quantify this uniformity, we divided the 426-μm scanning range into five equal intervals and calculated the mean and standard deviation of bead-profile FWHMs along all three axes within each interval (Fig. 3D). The measured resolutions exhibited only modest variations across the scan range, indicating that the refractive scanning mechanism maintained consistent optical performance across different scan positions. Overall, these results validated the effectiveness of the analytical scan position calibration and demonstrated that Risley-prism-based refractive scanning enables accurate volumetric reconstruction and high-resolution imaging with good spatial uniformity.

### 2.4 Volumetric imaging of biological specimens

#### A. Label-free volumetric imaging of fresh mouse tissues

Having validated the scan calibration and optical performance, we next evaluated the refractive-scanning OPM system for label-free volumetric imaging of freshly excised mouse tissues, including the small intestine mucosa, kidney cortex, liver, and colon mucosa. Tissue autofluorescence was excited at 488 nm (approximately 3.0 mW for the small intestine and 6.6 mW for others, all measured at the sample) and collected through a 525/25-nm bandpass filter, without staining or exogenous fluorescent probes. The acquired oblique-plane image stacks were resampled and affine-transformed into Cartesian volumes following the calibrated scan trajectory and reconstruction procedure described above. Successive *xy*-sections at different imaging depths are shown for all four tissue types (Supplementary Movie S1).

In the small intestine, three-dimensional volume rendering revealed the spatial organization of intestinal villi, while orthogonal cross-sections resolved their internal morphology (Fig. 4A and Supplementary Movie S2). At shallower depths (*z* = 31.3 μm), the *xy-*sections exhibited a mosaic-like pattern of punctate autofluorescence associated with the epithelial cells lining the villi [37]. As the imaging depth increased (*z* = 41.1 and 51.8 μm), the cross-sectional contours of individual villi became progressively more distinct, revealing their epithelial boundaries surrounding relatively darker interior regions. The longitudinal *yz-* and *xz-*sections further delineated the elongated villous structures, with brightly fluorescent epithelial layers enclosing weakly fluorescent cores (arrows, Fig. 4A). The relatively narrow spaces between adjacent villi may reflect tissue compression by the coverslip used to stabilize the specimen during imaging.

**Figure 4.**
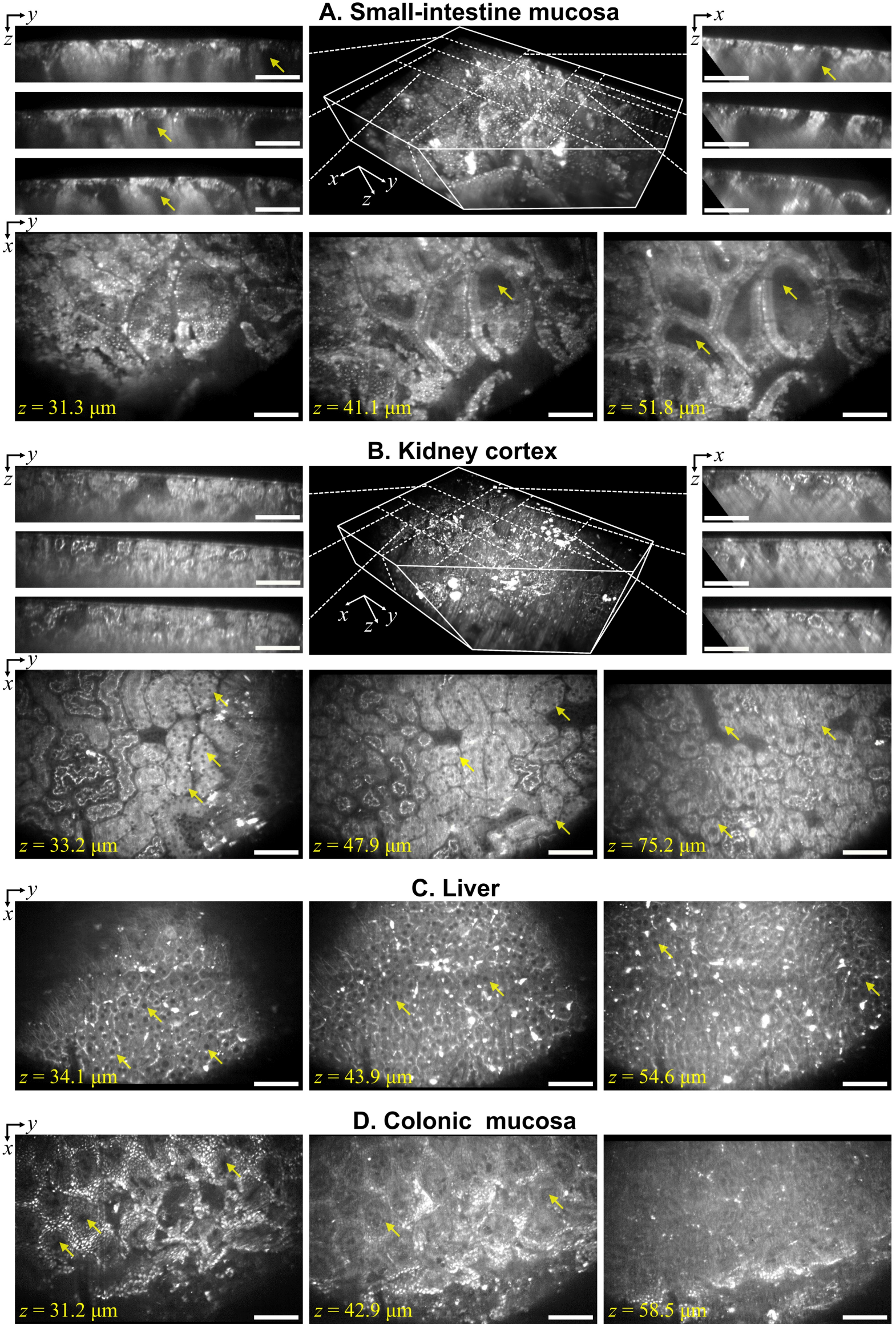
Label-free volumetric autofluorescence imaging of fresh mouse tissues. (A) Small-intestinal mucosa. The central 3D volume rendering and corresponding orthogonal sections reveal villous structures with fluorescent epithelial boundaries surrounding relatively dark villus cores (arrows). (B) Kidney cortex imaged through the intact surface, showing convoluted renal tubules, tubular lumens, and dark punctate features consistent with epithelial nuclei (arrows). In (A) and (B), dashed guides in the 3D renderings indicate the position of representative *yz*- and *xz*-sections, arranged to the left and right, respectively; shown below are *xy*-sections at three representative depths. (C) Representative *xy*-sections of liver tissue at three depths, revealing densely packed, polygonal hepatocyte-like profiles with dark nuclear regions (arrows). (D) Representative *xy*-sections of colonic mucosa at three depths, showing the characteristic rosette-like crypt profiles outlined by punctate autofluorescence (arrows), with relatively dark glandular regions. Scale bars: 100 μm.

We next imaged the kidney cortex directly through the intact surface of a freshly excised mouse kidney, without physical sectioning (Fig. 4B). The reconstructed volume resolved numerous convoluted renal tubules, exhibiting circular, elongated, or irregular profiles depending on their orientation and imaging depth. Successive *xy-*sections (z = 33.2, 47.9, and 75.2 μm) revealed the gradual evolution of their tubular structures, including well-defined tubular walls and lumens, as well as dark punctate features consistent with epithelial nuclei (arrows, Fig. 4B) [38, 39]. Orthogonal sections and three-dimensional rendering of an additional reconstructed volume (Supplementary Movie S3) further demonstrated the spatial continuity and complex arrangement of the convoluted renal tubules (see Supplementary Fig. S11 for *xy*-sections from the same volume).

Label-free imaging of fresh mouse liver tissue revealed a distinct cellular architecture (Fig. 4C). Successive *xy-*sections exhibited densely packed, polygonal hepatocyte-like profiles forming a characteristic honeycomb-like pattern, with dark nuclear regions distinguishable against the surrounding cytoplasmic autofluorescence (arrows, Fig. 4C) [40, 41]. The evolution of these cellular profiles across successive depths further demonstrated depth-resolved visualization of liver microarchitecture.

In the colon mucosa, successive *xy-*sections revealed the characteristic arrangement of closely packed, relatively straight colonic crypts (Fig. 4D). At shallower depths (*z* = 31.2 and 42.9 μm), the crypts exhibited distinct rosette-like cross-sectional profiles, with bright punctate autofluorescence outlining relatively dark glandular regions (arrows, Fig. 4D). This contrast may arise from preferential autofluorescence of the intercrypt lamina propria, whereas the weaker fluorescence within the crypts may partly reflect the abundance of mucin-rich goblet cells exhibiting relatively weak autofluorescence [42]. These profiles became less distinct at greater depths (e.g., *z =* 58.5 μm), reflecting reduced morphological contrast with increasing imaging depth.

Together, these results demonstrate that the refractive-scanning OPM system can resolve cellular-scale morphological features and three-dimensional tissue architecture in fresh, unstained biological specimens. The clearly delineated villous epithelium, renal tubules, hepatocyte-like cellular patterns, and colonic crypts provide complementary evidence of high-resolution volumetric imaging across diverse tissue types, supporting the feasibility of the proposed refractive scan–descan architecture.

#### B. Depth-resolved volumetric imaging of the developing zebrafish vasculature

To demonstrate the capability of refractive-scanning OPM for volumetric imaging of intricate biological structures, we imaged the fluorescently labeled vasculature of a zebrafish larva at approximately 4 days post-fertilization (dpf). To extend the anatomical coverage beyond the native imaging field of the 60× primary objective (O1), 10 spatially overlapping volumes were acquired and stitched (see Methods), yielding a composite volume spanning 2305 μm (*x*) × 638 μm (*y*) × 116 μm (*z*). The depth-encoded MIP reveals an extensive vascular network encompassing the cranial, truncal, visceral, and caudal regions (Fig. 5A). Although depth is encoded by color, the whole-volume MIP retains only the maximum-intensity voxel along each projection ray, potentially obscuring weaker vascular structures at different depths that overlap with brighter structures sharing the same lateral coordinates.

**Figure 5.**
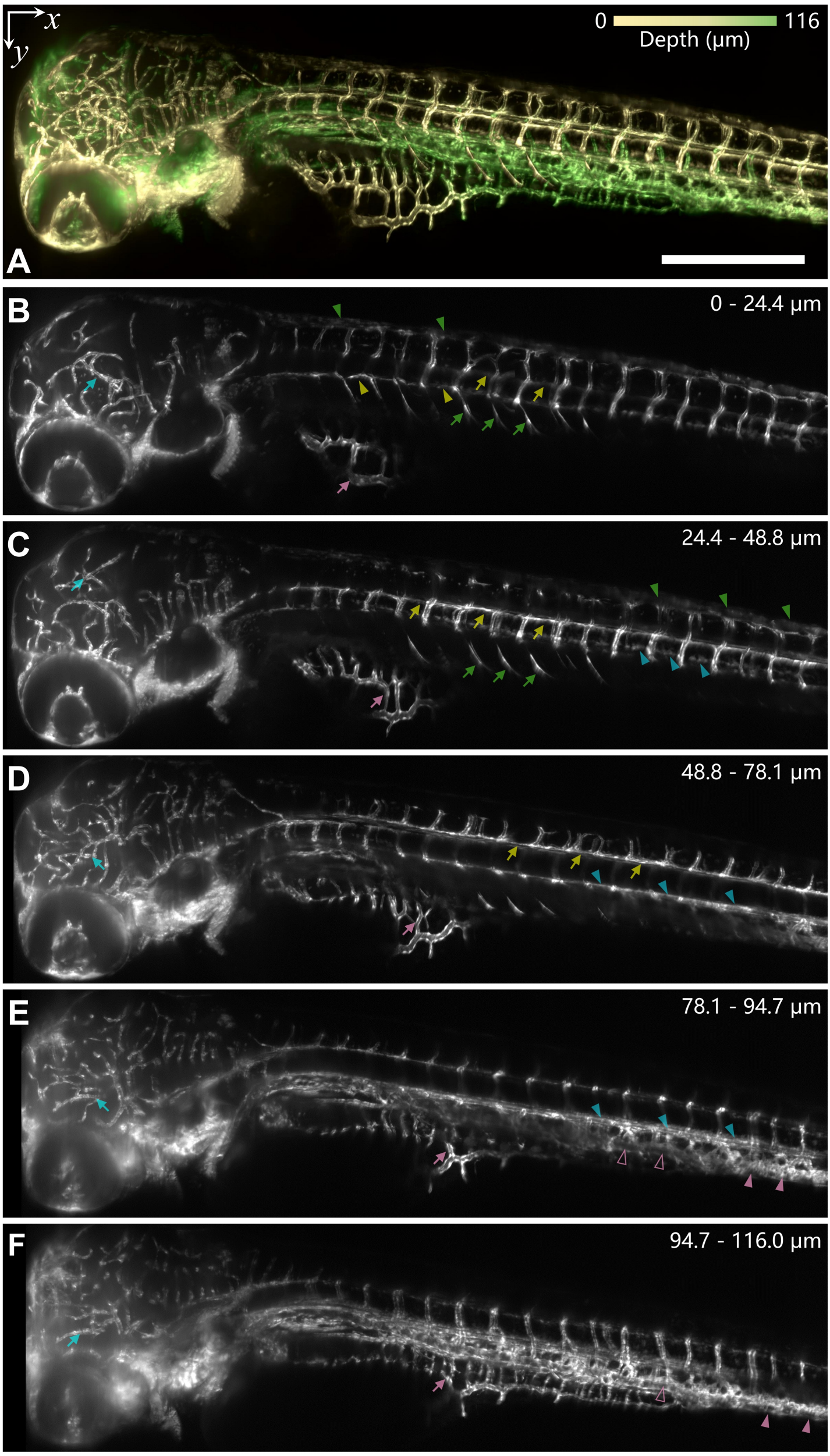
Depth-resolved volumetric imaging of the developing zebrafish vasculature. (A) Depth-encoded maximum intensity projection (MIP) of the fluorescently labeled vasculature of a zebrafish larva at approximately 4 days post-fertilization (dpf), obtained from the stitched volume. (B–F) MIPs of five contiguous depth slabs extracted from the reconstructed volume, with the corresponding depth ranges indicated in the upper-right corner of each panel. (B) Superficial vascular structures, including putative parachordal vessels (PAVs), vertebral arteries (VTAs), and developing intercostal vessels (ICVs). (C) Progressive delineation of the VTA and its connections with intersegmental vessels (ISVs), together with portions of the dorsal aorta (DA). (D) Clear visualization of the spatially distinct VTA and DA over an extended longitudinal distance, along with their connections to the ISVs. (E) Delineation of the major axial arterial and venous vessels, including the DA and posterior cardinal vein (PCV). (F) Visualization of the intricate reticular architecture of the caudal venous plexus and apparent connections between the intestinal and axial vasculature. Representative trunk and tail vascular structures are indicated by yellow arrows (VTA), yellow arrowheads (PAV), green arrows (ICV), green arrowheads (DLAV), and cyan arrowheads (DA). Open magenta arrowheads indicate the PCV, whereas magenta arrowheads indicate the caudal venous plexus. Magenta arrows highlight constituent vessels of the subintestinal plexus, from its ventral portions associated with the subintestinal vein (SIV) in the superficial slabs to portions extending toward the axial vasculature in the deeper slabs. Cyan arrows identify fine cranial vessels at different imaging depths. Scale bar: 400 μm.

To better appreciate the three-dimensional vascular organization, we generated MIPs of five contiguous depth slabs from the reconstructed volume (Figs. 5B–F). Within the most superficial slab (Fig. 5B; 0-24.4 μm), a relatively discontinuous longitudinal vessel, tentatively identified as the developing parachordal vessel (PAV), can be discerned (yellow arrowheads), together with a fainter longitudinal vascular structure consistent with a developing vertebral artery (VTA) at a more dorsal position (yellow arrows) [43]. Also notable are the regularly spaced, obliquely oriented vascular branches extending ventrally from the vicinity of the PAV, characteristic of developing intercostal vessels (ICVs) (green arrows) [44]. Portions of the dorsal longitudinal anastomotic vessel (DLAV; green arrowheads) and the superficial component of the subintestinal plexus, including the subintestinal vein (SIV) and its associated branches (magenta arrow), are also discernible [43, 45, 46].

In the subsequent depth slab (Fig. 5C; 24.4-48.8 μm), the putative PAV becomes less conspicuous, whereas the VTA is visualized over a greater longitudinal extent (yellow arrows), with its connections to the intersegmental vessels (ISVs) becoming increasingly discernible. Additional segments of the obliquely oriented ICVs are resolved (green arrows), while portions of the dorsal aorta (DA) begin to come into view (cyan arrowheads). The DLAV is also revealed at additional longitudinal portions (green arrowheads), reflecting its varying trajectory through the imaging volume.

At intermediate depths (Fig. 5D; 48.8-78.1 μm), the VTA (yellow arrows) and DA (cyan arrowheads) appear as two clearly distinguishable, nearly parallel longitudinal vessels extending across multiple somites. Their respective connections with the ISVs are readily discernible, illustrating the capability of the system to resolve both extended vascular trajectories and fine local vascular junctions.

In the deeper slab (Fig. 5E; 78.1-94.7 μm), the VTA becomes largely excluded from the selected depth range, whereas the major axial vessels, including the DA (cyan arrowheads) and posterior cardinal vein (PCV, open magenta arrowheads), become prominent. Further caudally, the venous network exhibits an increasingly complex plexiform morphology (magenta arrowheads), consistent with the developing caudal venous plexus [43]. Its reticular organization is particularly evident in the deepest slab (Fig. 5F; 94.7 -116.0 μm), where numerous constituent vascular branches and interconnections can be distinguished.

Across the depth slabs, another conspicuous feature is the basket-like architecture of the subintestinal plexus (magenta arrows, Figs. 5B-5F). While its ventral venous component associated with SIV is predominantly visualized in the superficial slabs, progressively deeper slabs reveal additional constituent vessels of the plexus and their apparent connections with the axial vasculature [43, 45, 46]. The complementary structural information revealed at different depths allows the three-dimensional organization of this vascular network to be better appreciated than in the whole-volume MIP. Similarly, distinct subsets of the densely interconnected cranial vasculature (cyan arrows, Figs. 5B-5F), as well as vascular pathways spanning the cranial-truncal junction, become discernible at different imaging depths [43, 47]. These complementary depth-resolved views provide a more comprehensive appreciation of the three-dimensional organization of the vascular network than the whole-volume MIP alone.

Collectively, these results demonstrate the capability of refractive-scanning OPM, in conjunction with volumetric stitching, to achieve extended anatomical coverage without sacrificing the fine structural information afforded by high-resolution volumetric imaging. The reconstructed volume reveals vascular architecture across multiple spatial scales, ranging from the overall organization of the circulatory system and extended longitudinal vascular trajectories to fine secondary branches, local vascular junctions, and intricate vascular plexuses.

## 3. Discussion

In summary, we have developed and experimentally demonstrated a pupil-conjugated refractive scanning architecture for oblique-plane microscopy using a synchronously counter-rotating Risley-prism pair. By exploiting predominantly one-dimensional angular steering and a quasi-stationary beam pivot, this architecture enables approximately tilt-invariant oblique-plane scanning and fluorescence de-scanning while maintaining an in-line optical train from the primary to the secondary objectives. The prototype system achieved a three-dimensional FOV of approximately 426 μm (*x*) × 741 μm (*y*) × 140 μm (*z*), with near-waist PSF FWHMs of 1.12 μm (*x*) × 0.77 μm (*y*) × 1.96 μm (*z*). Averaged across 21 depth groups spanning ±70 μm around the light-sheet waist, the corresponding PSF FWHMs were 1.404 µm (*x*) × 1.033 µm (*y*) × 2.690 µm (*z*). Its volumetric imaging capability was demonstrated through label-free imaging of freshly excised mouse tissues and fluorescence imaging of transgenic zebrafish larvae *in vivo*. These results establish refractive beam steering as a viable alternative to conventional reflective scanning, expanding the optical design possibilities for swept OPM.

A previous refractive scanning approach explored for swept OPM employed an 11-mm-thick sapphire window [26]. Tilting the window produces a lateral displacement of the transmitted beam while preserving its propagation direction. However, the resulting displacement depends strongly on the incident ray angle. When positioned in an image-conjugate space traversed by noncollimated fluorescence rays, the thick refractive window can introduce substantial aberrations that degrade image quality. In comparison, the Risley-prism pair operates as an angular scanner and can be positioned in a pupil-conjugate space, where the epi-fluorescence ray bundles are approximately collimated (depending on the extent of defocus of the point source on the oblique illumination plane). Although the prism-induced angular deflection also depends on the incident ray direction, this arrangement facilitates aberration control while enabling simultaneous illumination scanning and fluorescence de-scanning. The feasibility of the proposed approach is supported by ZEMAX simulations (Supplementary Note S3 and Figs. S6-S7) and experimental validations including PSF characterization and biological tissue imaging, which demonstrated consistent imaging performance across the scanning range.

An important advantage of the proposed refractive scanning architecture is its in-line geometry, which may facilitate the development of compact and probe-based OPM systems. Although the present prototype employs a 60× primary objective and a relatively compact optical train, realizing a handheld imaging probe will require further minimization of the illumination and detection modules. In particular, the bulky sCMOS camera remains a major obstacle to integrating the detection module into a slender probe. One potential solution is to relay the magnified intermediate image through a high-density coherent fiber bundle to a remotely located image sensor [48], although the associated trade-offs in spatial resolution and light collection efficiency must be carefully considered. Beyond handheld applications, the in-line architecture may also facilitate integration into incubator-compatible imaging platforms for longitudinal observations, provided that the mechanical and environmental stability of the motorized prism scanner can be established.

A further limitation of the current prototype is its volumetric imaging speed, which is primarily constrained by the selected precision rotary motors. Future improvements will focus on faster rotary actuators and bidirectional scanning to increase the volumetric acquisition rate. Together with further optimization of the illumination and detection optics, these developments may enable more compact and versatile OPM instruments for longitudinal biological imaging and real-time tissue examination.

## 4. Materials and methods

### 4.1 System details

The Risley-prism-based refractive scanning OPM system comprises three modules: (i) a linearized main optical path extending from the primary objective (O1), through the Risley-prism scanner, to the secondary objective (O2); (ii) an initial light-sheet generation module that introduces excitation through the focal region of O2; and (iii) an intermediate image detection module. The design considerations underlying each module, together with the selection of key optical components, are detailed below. Optical components and principal system parameters are summarized in Supplementary Table S1.

#### Linearized main optical path (O1 to O2)

To achieve a compact configuration suitable for imaging biological specimens, we selected a 60× water-immersion high-NA objective (UPLSAPO60XW, Olympus) as O1, featuring an NA of 1.2, an EFL of 3.0 mm, and a working distance of 0.28 mm. Its field number of 26.5 mm corresponds to a nominal sample-side FOV diameter of approximately 442 μm. Ideally, to match the full acceptance angle of O1, the secondary objective (O2) should have an NA of at least 0.9 in air, as prescribed by the remote focusing condition [34]. However, to provide sufficient clearance for the tilted tertiary objective (O3), we selected a 50× 0.75 NA dry objective (M Plan Apo HR Infinity Corrected, Mitutoyo) with an EFL of 4.0 mm and a working distance of 5.2 mm. This configuration provides sufficient space for accommodating O3 and introducing the initial oblique illumination plane through the focal region of O2 (as detailed shortly). Consequently, the effective (or usable) semi-acceptance angle of O1 is limited to approximately 48.6°, corresponding to an effective sample-side NA of approximately 1.0 in water.

The Risley-prism scanner was positioned between two symmetric 4f relays, each comprising a scan lens (SL1/SL2) and a tube lens (TL1/TL2). These relays conjugated the effective pivot plane of the prism scanner to the rear focal planes of O1 and O2, respectively. Each tube lens was a 75-mm-EFL achromatic doublet (GCL-010654A, Daheng Optics), whereas each scan lens was a Plössl-type assembly comprising two 150-mm-EFL achromatic doublets (GCL-010605A, Daheng Optics), yielding an effective focal length of approximately 75 mm. The resulting approximately 1:1 relays supported pupil conjugation and the required overall relay magnification for remote focusing.

#### Initial light-sheet generation

Excitation light was introduced from the intermediate image space, near the common focal region of O2 and O3. Specifically, a 488 nm laser beam delivered through a single-mode fiber (NA = 0.13-0.15; mode-field diameter = 3.5 ± 0.5 μm, DH-FSM450-FC-2, Daheng Optics) was collimated using a 6.2-mm-EFL aspheric lens (AC90519-A, LBTEK). This collimated Gaussian beam was expanded using a cylindrical 4f-system (CL1, f = 25 mm; CL2, f = 75 mm) and subsequently focused by a 50-mm-EFL cylindrical lens (CL3) to generate an elliptical Gaussian light sheet. An adjustable slit placed before CL3 controlled the illumination NA. The light-sheet waist was positioned to intersect the optical axis of O2 at its focal point, with the initial illumination plane tilted by approximately 37° relative to the O2 optical axis. This geometry corresponds to an approximately 2.4 mm lateral offset of the illumination beam at the rear aperture of O2.

#### Intermediate image detection

The tertiary objective (O3; Nikon Plan Apo λ 20× 0.75 NA) was tilted to focus onto the oblique intermediate image formed by O2. O3 was paired with a 135-mm-EFL imaging lens for fluorescent-bead characterization and a 50-mm-EFL imaging lens for biological imaging. Fluorescence was recorded by an sCMOS camera (pco.edge 4.2 M CLHS). Since O3 is corrected for a 170-μm-thick coverslip, a custom 3D-printed coverslip holder was installed in front of O3 to minimize spherical aberration. The resulting overall magnifications of the imaging system were 18× for resolution characterization and 6.67× for biological imaging, corresponding to effective sample-plane pixel sizes of approximately 0.361 μm and 0.975 μm, respectively.

#### Motorization and synchronization of the Risley-prism scanner

The Risley-prism pair comprised two identical N-BK7 prisms with a wedge angle of α = 3.88° (#35-736, Edmund Optics), each mounted in a motorized precision rotation mount (KPRM1E/M, Thorlabs). The two prisms were driven in synchronized counter-rotation using a custom Python control program. During constant-speed acquisition, an individual-prism angular increment of approximately 0.125° per frame produced a beam-deflection increment of approximately 0.00885° near the scan center, corresponding to a sample-space displacement of approximately 0.463 μm for the 3.0-mm-EFL O1, as estimated from Eq. (S10). The spatial sampling interval decreases toward the scan extrema because of the nonlinear angle-to-position relationship.

The prisms rotated continuously in opposite directions with equal prescribed angular speeds and acceleration magnitudes. Depending on the available camera frame rate, the angular speed of each prism was adjusted between 2.5°/s and 25°/s. Camera acquisition was synchronized using external-trigger pulses generated by the counter output of a data acquisition device (USB-6341, National Instruments), with the trigger frequency adjusted accordingly from 20 to 200 Hz. A total of 2880 frames were acquired over a nominal 360° mechanical rotation and divided into two monotonic optical scanning branches for reconstruction. The angular position corresponding to each frame was calculated from the acquisition timing and the prescribed motor-motion profile for subsequent scan-coordinate resampling.

#### Optical simulations

Optical simulations were performed in ZEMAX using models incorporating the relay lenses and Risley-prism pair, with O1 and O2 represented by paraxial lenses with focal lengths of 3 and 4 mm, respectively. Geometrical spot analysis was performed at 488 nm (525 nm) for the illumination (detection) path, using an object-space NA of 0.75 for the detection path, a Gaussian apodization factor of 1.0, three object-height fields for the image-quality comparison, and five individual-prism rotation magnitudes from 0° to 180° in 45° increments. Fluorescence descanning stability was evaluated by using the scanned central illumination-point positions predicted by the 488-nm excitation model as object positions in a corresponding 525-nm collection model. The image plane was held fixed across configurations within each analysis. Full simulation procedures and results are provided in Supplementary Note S3.

### 4.2 Scan-position mapping and PSF characterization

#### Scan-position mapping and spatial resampling

Each acquired oblique-plane frame was assigned a sample-space coordinate according to *x_i_* ≈ *M* × *f*_O1_ × *g*_3*x*_(Δ*ф_i_*), where *M* denotes the angular magnification of the relay optics, *f*_O1_ the focal length of O1, and *g*_3*x*_(Δ*ф_i_*) the output direction cosine calculated by the analytical beam-steering model (Supplementary Note S1). To correct the nonuniform spatial sampling, the acquired frames were sorted by their calculated scan coordinates and linearly interpolated onto a uniformly spaced grid. Each monotonic scanning branch was resampled onto 1440 equally spaced frames, followed by an affine transformation to reconstruct the Cartesian volumes (Supplementary Note S4).

#### PSF measurement

The three-dimensional point spread function (PSF) was characterized using 300-nm fluorescent beads embedded in 1% agarose. Reconstructed volumes were analyzed in MATLAB after resampling to an isotropic voxel size of 0.361 μm. Bead candidates were identified by intensity thresholding followed by three-dimensional connected-component analysis. For each selected bead, a 19 × 19 × 19-voxel region centered on its intensity maximum was extracted. One-dimensional intensity profiles along the *x-*, *y-*, and *z-*axes were background-subtracted and linearly interpolated at fourfold finer spacing, from which FWHMs were calculated. Profiles were normalized to their background-subtracted peak values for display. For depth-dependent PSF analysis, beads were divided into 21 depth groups with centers spaced 7 μm apart. Profiles lacking valid half-maximum crossings on both sides of the central peak were excluded. Mean FWHMs and standard deviations along all three axes were calculated separately for each depth group (Fig. 3B). Representative bead profiles at different depths are provided in Supplementary Fig. S10.

To assess PSF uniformity along the scan axis, the approximately 426-μm scanning range was divided into five equal regions. For the regional analysis in Fig. 3D, to minimize depth-dependent variation, only beads with centers within ±3.61 μm of the light-sheet waist were considered. Candidates with incomplete, saturated, overlapping, or irregular intensity profiles were excluded, resulting in 163, 175, 162, 150, and 106 beads included in the five regions, respectively. For each region, the mean and standard deviation of the bead PSF FWHMs were calculated along the *x*-, *y*-, and *z*-axes.

### 4.3 Volumetric registration and stitching

For the extended-field imaging in Fig. 5, 10 spatially overlapping volumes were acquired by translating the zebrafish along the light-sheet scanning direction (*x*-axis) in steps of approximately 250 μm. Each volume was first reconstructed individually on a Cartesian grid with an isotropic voxel spacing of 0.975 μm. Adjacent volumes were then registered by estimating three-dimensional translations that maximized the normalized cross-correlation of high-pass-filtered image intensities within their overlapping regions. The pairwise translations were accumulated to position all volumes on a common grid. Overlapping voxels were fused by weighted averaging, with weights tapered toward the boundaries of each volume’s valid imaging region. The resulting stitched volume was used to generate the whole-volume and depth-slab MIPs shown in Fig. 5.

### 4.4 Mouse tissue preparation and imaging

Fresh tissues were collected from a 12-week-old male ICR mouse following euthanasia by cervical dislocation. The kidney, liver, colon and small intestine were harvested and rinsed with phosphate-buffered saline (PBS). Surrounding adipose and connective tissues were removed from the kidney, which was then imaged intact with the cortical surface facing the primary objective. An intact liver lobe was used for liver imaging, whereas the small intestine and colon were cut into segments. All samples were maintained in PBS on ice and imaged within 4 h of excision.

For imaging, tissue specimens were placed in 35-mm-diameter plastic Petri dishes and supported by preformed solid paraffin bases (melting point, 60–62 °C). A coverslip was used to gently flatten and stabilize the tissue surface. Imaging was performed in an upright configuration, with PBS maintaining tissue hydration and serving as the immersion medium. All tissues were imaged without staining or exogenous fluorescent probes. Autofluorescence was excited at 488 nm and detected through a 525/25-nm bandpass emission filter (FBH525-25, Thorlabs).

All mouse procedures were conducted in accordance with institutional guidelines for animal care and use and were approved by the Animal Ethics Committee of the University of Science and Technology of China.

### 4.5 Zebrafish preparation and imaging

Transgenic zebrafish larvae expressing GFP in vascular endothelial cells (Flk1-GFP) were imaged at approximately 4 days post-fertilization (dpf). The larvae were immobilized in 2% low-melting-point agarose in a glass-bottom dish and imaged in an upright configuration. GFP fluorescence was excited at 488 nm and detected through a 525/25-nm bandpass emission filter (FBH525-25, Thorlabs). Three-dimensional datasets were acquired by scanning the oblique illumination plane through the specimens and reconstructed using the scan-position calibration and reconstruction procedure described above.

All zebrafish procedures were conducted in accordance with institutional guidelines for animal care and use and were approved by the Animal Ethics Committees of the University of Science and Technology of China and Soochow University.

## Data availability

The data supporting the main findings of this study are presented in the Article and its Supplementary Information. The raw imaging data and processed datasets are available from the corresponding author upon reasonable request.

## Acknowledgement

This work was supported by the Basic Research Program of Jiangsu (Grant No. BK20251816), the Beijing Hospitals Authority Special Fund for Clinical Medicine Development (Grant No. YGLX202509), the Fundamental Research Funds for the Central Universities (Grant No. WK2030000074), and the National Natural Science Foundation of China (Grant No. 62675313).

