## Supplementary Information for "In-line Oblique-plane Microscopy Enabled by Refractive Beam Steering"

**liangwenxuan@ustc.edu.cn*


The supplementary information contains

- Supplementary Notes S1 – S4
- Supplementary Figures S1 – S11
- Supplementary Movies S1 – S3
- Supplementary Table S1

### I. Supplementary Notes

#### S1. Analytical derivation of 1D beam deflection using a Risley-prism pair

In conventional single-objective oblique light-sheet microscopy, galvanometric scanners are commonly placed at a plane conjugate to the objective pupil, where their angular rotation introduces controlled angular modulation of the excitation beam. Due to the Fourier relationship between the objective pupil plane and the focal plane, this angular modulation is converted into lateral displacement of the excitation light sheet in the sample plane.

In this work, a Risley prism pair is introduced as a refractive alternative to the galvanometric scanner for light-sheet scanning. Prism rotation provides controlled angular modulation of the excitation beam by modifying the output beam direction. For swept light-sheet scanning, the required beam-steering behavior is predominantly one-dimensional angular modulation, in which only one direction cosine component varies significantly while the orthogonal component remains negligible.

This note establishes the general beam-pointing model of the Risley-prism pair and derives the predominantly one-dimensional angular steering produced by synchronized counter-rotation. The mapping from output direction to sample-space scan position is described in Supplementary Note S4.

##### 1. General beam-pointing model of a Risley prism pair

The beam-steering characteristics of the Risley prism pair were analyzed using a previously reported general beam-pointing model[1]. The optical configuration and coordinate system adopted in the analysis are illustrated in Fig. S1. A pair of identical wedge prisms, each with refractive index $n$ and wedge angle $\alpha$, can steer a normally incident beam $\hat{\kappa}_1$ to an output direction characterized by the polar angle $\theta$ and azimuthal angle $\psi$.

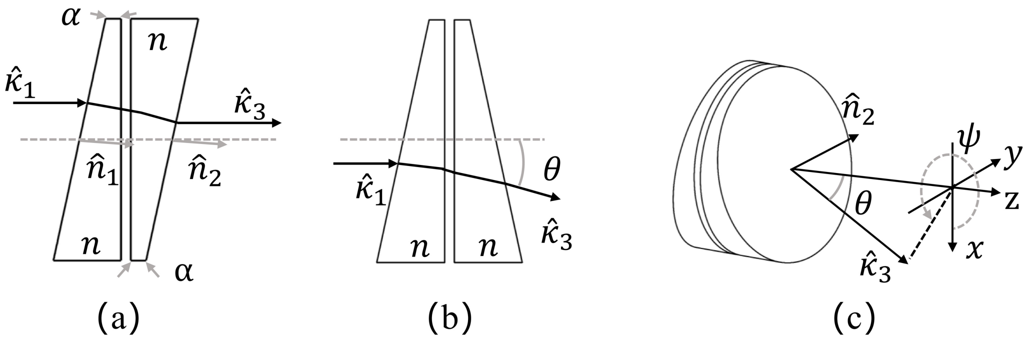


**Figure S1. Geometry and coordinate definitions of the Risley prism pair used in the beam-pointing analysis.** (a) Side view of the prism pair with wedge normal vectors $\hat{n}_1$ and $\hat{n}_2$ aligned ($\phi = 0°$). The output beam is laterally offset but remains parallel to the incident beam at this orientation. (b) Side view with wedge normal vectors $\hat{n}_1$ and $\hat{n}_2$ oriented oppositely ($\phi = 180°$). The output beam reaches its maximum polar angle at this orientation. (c) A perspective view showing the definition of the laboratory coordinate system. The polar angle $\theta$ is measured between $\hat{\kappa}_3$ and the optical axis $\hat{z}$, while the azimuthal angle $\psi$ is measured in the *xy*-plane from the $+x$ axis to the projection of $\hat{\kappa}_3$ onto that plane.

We first consider the scanning trajectory generated by fixing the first prism and rotating the second prism. The relative prism azimuth is denoted by $\phi$, with $\phi = 0$ corresponding to the aligned wedge-normal configuration shown in Fig. S1a. For a normally incident input beam, the direction cosine vector of the outgoing beam, $\hat{\kappa}_3 = (\kappa_{3x}, \kappa_{3y}, \kappa_{3z})$, is given by the previously reported beam-pointing model[1]:

$$\begin{bmatrix} \kappa_{3x} \\ \kappa_{3y} \\ \kappa_{3z} \end{bmatrix} = \begin{bmatrix} \cos\psi \sin\theta \\ \sin\psi \sin\theta \\ \cos\theta \end{bmatrix} = \begin{bmatrix} \beta \sin\alpha + \cos\phi \cdot \sin\alpha \cdot \mathcal{L}(\phi) \\ \sin\phi \cdot \sin\alpha \cdot \mathcal{L}(\phi) \\ (1 + \beta \cos\alpha) + \cos\alpha \cdot \mathcal{L}(\phi) \end{bmatrix}, \tag{S1}$$

where

$$\beta \doteq \sqrt{n^2 - \sin^2\alpha} - \cos\alpha, \qquad \gamma(\phi) \doteq \cos\alpha + \beta(\cos^2\alpha + \cos\phi \cdot \sin^2\alpha),$$

and

$$\mathcal{L}(\phi) \doteq \sqrt{1 - n^2 + \gamma^2(\phi)} - \gamma(\phi).$$

As an illustrative example, we calculated the direction cosines for a pair of wedge prisms with $n = 1.522242$ for N-BK7 at 488 nm and $\alpha = 3.88°$. With prism #1 fixed, Fig. S2a plots $\kappa_{3x}(\phi)$

and $\kappa_{3y}(\phi)$ as the relative prism azimuth $\phi$ of prism #2 varies from 0 to $2\pi$, while Fig. S2b shows the corresponding trajectory in the $\kappa_{3x}$-$\kappa_{3y}$ plane.

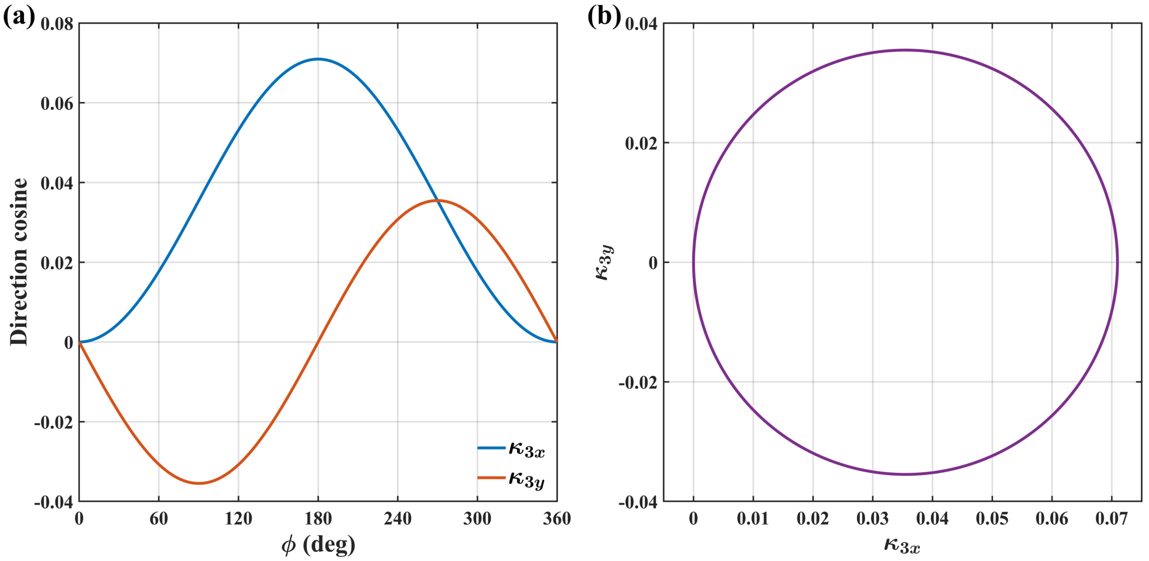


**Figure S2. Beam-pointing behavior of the Risley prism pair with prism #1 fixed and prism #2 rotating.** (a) Direction cosine components $\kappa_{3x}$ *and* $\kappa_{3y}$ as functions of the relative azimuth $\phi$ over $0 \leq \phi \leq 2\pi$. (b) Corresponding trajectory in the $\kappa_{3x}$-$\kappa_{3y}$ plane. The approximately circular trajectory indicates coupled two-dimensional angular steering.

As shown in Fig. S2a, $\kappa_{3y}(\phi)$ follows an approximately sinusoidal variation and changes sign over one complete rotation. During the first half-cycle $(0 < \phi < \pi)$, $\kappa_{3y} < 0$, corresponding to the deflection of the outgoing beam towards the $(-y)$ half-space, with the maximal deflection occurring near $\phi = \pi/2$. During the second half-cycle $(\pi < \phi < 2\pi)$, $\kappa_{3y} > 0$, and the beam is instead deflected towards the $(+y)$ half-space, reaching its maximum near $\phi = 3\pi/2$. In contrast, $\kappa_{3x}(\phi)$ also varies approximately sinusoidally but remains non-negative throughout the rotation, indicating that the outgoing beam is always deflected towards the $(+x)$ half-space, consistent with Fig. S2a, with the maximal $x$-deflection occurring at $\phi = \pi$. These observations are consistent with the expected beam deflection as prism #2 rotates relative to the fixed prism #1.

Furthermore, the trajectory in the $\kappa_{3x}$-$\kappa_{3y}$ plane is approximately circular (Fig. S2b), with its center displaced from the origin. This behavior is consistent with the mathematical model: for a small wedge angle $\alpha$, the variation of $\gamma(\phi)$ over $\phi \in [0,2\pi]$ is of order $\alpha^2$ resulting in only weak angular dependence of $\mathcal{L}(\phi)$; to be more specific, $\gamma(0) - \gamma(\pi) = 2(\mathrm{n} - 1)\alpha^2 + O(\alpha^4)$, and $\mathcal{L}(0) - \mathcal{L}(\pi) = 2(\mathrm{n} - 1)^2\alpha^2 + O(\alpha^4)$. The near-constancy of $\mathcal{L}(\phi)$ gives rise to the quasi-circular trajectory of the pointing vector of the outgoing beam. The coupled variations of the $\kappa_{3x}$ and $\kappa_{3y}$ thus represent a two-dimensional angular sweep rather than a one-dimensional scan.

For light-sheet scanning, the output beam should vary predominantly along a single transverse direction. We therefore rotate both prisms synchronously in opposite directions to obtain a predominantly one-dimensional scanning trajectory, as derived below.

#### 2. One-dimensional beam steering under synchronized counter-rotation

To realize one-dimensional beam steering, we can rotate the two prisms synchronously with the same angular speed but in opposite directions. While Eq. (S1) applies only to the case where prism #1 stays stationary and prism #2 rotates, we can readily extend it to the scenarios where two prisms counter-rotate synchronously. Specifically, using the global coordinate system adopted in Eq. (S1) and depicted in Fig. S1, and taking the configuration depicted in Fig. S1b as the initial configuration (corresponding to prism #2 rotating by $\pi$ from the case shown in Fig. S1a), synchronized counter-rotation of prism #1 by $-\Delta\phi/2$ and prism #2 by $+\Delta\phi/2$ can be decomposed into two steps:

1) Rotating prism #2 by $\phi = \pi + \Delta\phi$ with prism #1 fixed, as described by Eq. (S1), getting

$$\kappa_{3x}(\pi + \Delta\phi) = \beta \sin\alpha + \mathcal{L}(\pi + \Delta\phi)\cos(\pi + \Delta\phi)\sin\alpha,$$

$$\kappa_{3y}(\pi + \Delta\phi) = \mathcal{L}(\pi + \Delta\phi)\sin(\pi + \Delta\phi)\sin\alpha.$$

2) Rotate the entire system (backwards) by $-\Delta\phi/2$, since the incident beam is parallel to the z-axis and thus rotation-invariant. Mathematically, the final direction cosines, denoted by $\hat{g}_3 = (g_{3x}, g_{3y}, g_{3z})$, are related to $\kappa_{3x}$ and $\kappa_{3\mathrm{y}}$ obtained in Eq. (S1) via a global backward rotation,

$$g_{3x} + jg_{3y} = \left(\kappa_{3x}(\phi) + j\kappa_{3y}(\phi)\right)\left[\cos\left(-\frac{\Delta\phi}{2}\right) + j\sin\left(-\frac{\Delta\phi}{2}\right)\right]. \tag{S2}$$

Some algebra gives

$$g_{3x}(\Delta\phi) = (\beta - \mathcal{L}(\pi + \Delta\phi)) \cos\left(\frac{\Delta\phi}{2}\right) \sin\alpha,$$

$$g_{3y}(\Delta\phi) = (-\beta - \mathcal{L}(\pi + \Delta\phi)) \sin\left(\frac{\Delta\phi}{2}\right) \sin\alpha.$$

We therefore calculated and plotted $g_{3x}(\Delta\phi)$ and $g_{3y}(\Delta\phi)$ as $\Delta\phi$ increased from 0 to $2\pi$ (Fig. S3). Over this range, the prism pair transitions from the initial configuration (Fig. S1b) to an inverted configuration, with each prism undergoing a $180°$ rotation. The results show that beam deflection occurs predominantly along the *x*-axis (i.e., within the *xz*-plane), while the *y*-component remains close to zero.

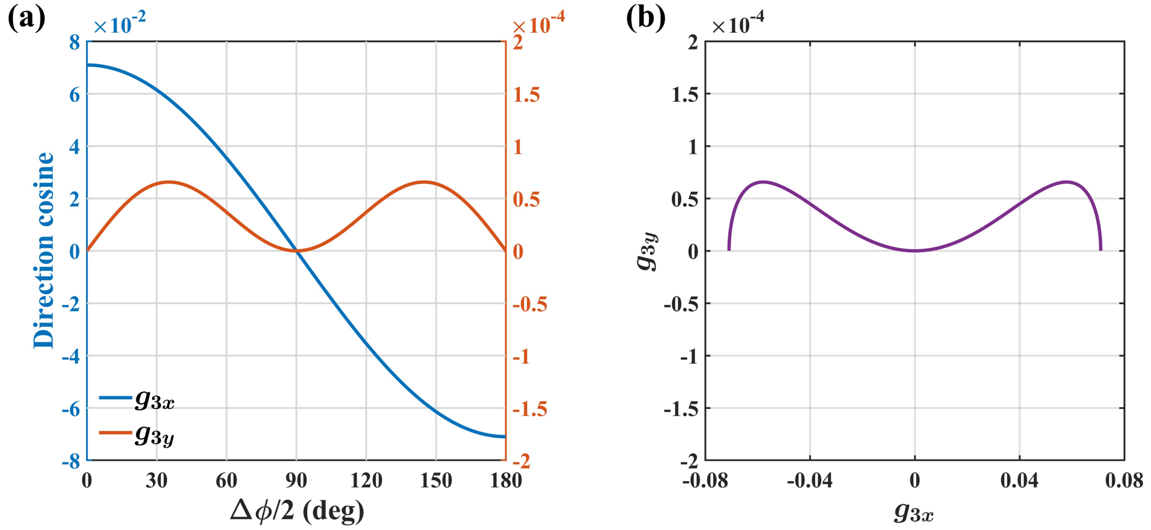



Figure S3. Beam-pointing behavior of the Risley prism pair under synchronized counter-rotation. (a) Direction cosine components $g_{3x}$ and $g_{3y}$ as functions of the individual-prism rotation angle $\Delta\phi/2$ over $0 \leq \Delta\phi/2 \leq \pi$. (b) Corresponding trajectory in the $g_{3x}$-$g_{3y}$ plane. The $g_{3y}$ component, approximately three orders of magnitude smaller than $g_{3x}$ component, indicates predominantly one-dimensional angular steering.

To further corroborate the numerical calculations, we derived the Taylor’s expansions of $\beta$, $\gamma(\phi)$ and $\mathcal{L}(\phi)$, each on the basis of the prior one, to the 2nd-order of the wedge angle α:

$$\beta = \sqrt{n^2 - \sin^2\alpha} - \cos\alpha = (n - 1) + \frac{n - 1}{2n}\alpha^2 + O(\alpha^4),$$

$$\gamma(\phi) = \cos\alpha + \beta(\cos^2\alpha + \cos\phi \cdot \sin^2\alpha) = n - \left((n - 1)(1 - \cos\phi) + \frac{1}{2n}\right)\alpha^2 + O(\alpha^4),$$

$$\mathcal{L}(\phi) = \sqrt{1 - n^2 + \gamma^2(\phi)} - \gamma(\phi) = (1 - n) - \left(\frac{n-1}{2n} + (n-1)^2(1 - \cos\phi)\right)\alpha^2 + O(\alpha^4).$$

From these we can obtain

$$g_{3x}(\Delta\phi) = 2(n-1)\alpha \cdot \cos\left(\frac{\Delta\phi}{2}\right) + O(\alpha^3), \tag{S3}$$

$$g_{3y}(\Delta\phi) = (n-1)^2(1 + \cos\Delta\phi)\alpha^3 \sin\left(\frac{\Delta\phi}{2}\right) + O(\alpha^5). \tag{S4}$$

These Taylor’s expansion results further reveal that, for a counter-rotating Risley-prism pair with a small wedge angle $\alpha$: (1) the predominant beam deflection within the *xz*-plane varies approximately cosinusoidally with the individual-prism rotation angle $\Delta\phi/2$, with an amplitude scaling linearly with $\alpha$; and (2) the outgoing beam deflection along the *y*-axis is negligible, with its leading non-zero term scaling as $O(\alpha^3)$. These findings are consistent with the predominantly one-dimensional beam-pointing trajectories shown in Fig. S3b and provide a theoretical basis for light-sheet scanning using a counter-rotating Risley-prism pair.

#### S2. Quasi-stationary pivot point of the Risley-prism scanner

This section derives the quasi-stationary pivot point of a counter-rotating Risley-prism pair under a first-order paraxial approximation and evaluates the prediction using ZEMAX ray tracing. The zero-gap simulation compares the predicted and fitted axial and transverse pivot coordinates, while the finite-gap simulation assesses whether an approximate pivot persists with a practical inter-prism separation.

##### 1. Paraxial derivation of the quasi-stationary pivot point

Building on the analytical demonstration of predominantly one-dimensional beam deflection by a counter-rotating Risley-prism pair (Supplementary Note S1), we further investigate the existence of a quasi-stationary pivot point by tracing an incident ray through the prism pair at different prism rotation angles.

Since the beam deflection is predominantly confined to the *xz*-plane (Fig. S3), we simplify the analysis by introducing an effective wedge angle, $\alpha_{\text{eff}}$, representing the projected refractive power within this plane. This simplification is supported by the cancellation of the transverse refractive contributions (i.e., within the *yz*-plane) from the two counter-rotating prisms, consistent with the negligible $\text{g}_{3\text{y}}$ derived in Supplementary Note S1.

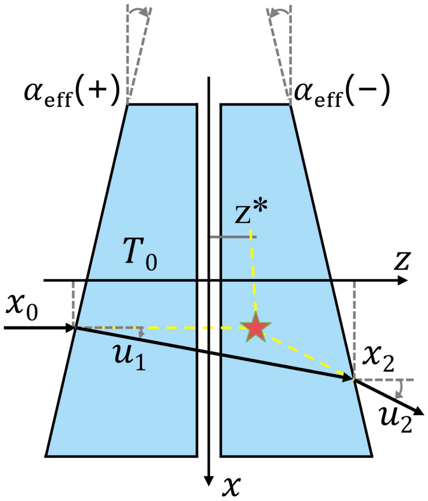



**Figure S4. Schematic geometry for the paraxial analysis of the quasi-stationary pivot point.** The z-axis origin is located at the symmetry plane of the prism pair, and the *x*-axis denotes the transverse scanning direction. Here, $\alpha_{eff}$ is the effective wedge angle in the *xz* plane, $T_0$ is the center thickness of each prism, $x_0$ is the incident ray height, and $u_1$ and $u_2$ are the internal and outgoing ray inclination angles, respectively. The inter-prism air gap is neglected.

For two identical prisms with wedge angle $\alpha$, counter-rotating by $\pm\Delta\phi/2$ from the configuration in Fig. S1b, the effective wedge angle within the *xz*-plane is, to the first order,

$$\alpha_{\text{eff}} = \alpha \cdot \cos\left(\frac{\Delta\phi}{2}\right).$$

Without loss of generality, we place the origin of the *z*-axis at the symmetry plane between the two back-to-back (rotating) prisms (Fig. S4). Consider an incident ray parallel to the *z*-axis, with an initial offset (i.e., ray height) $x_0 > 0$, as required by the generation of an oblique illumination plane. Under the paraxial approximation (as validated by the small wedge angle α), the inclination angle of the ray after refraction at the first wedge interface, denoted by $u_1$, is

$$u_1 = (1 - n^{-1})\alpha_{\text{eff}}\,,$$

where $n$ is the prism refractive index. Note that a positive inclination angle $u_1 > 0$ corresponds to deflection towards the positive $x$-direction, defined as downwards in Fig. S4 and Fig. S1.

Let $T(x)$ denote the thickness of each prism at the ray height $x$. To the first order in the wedge angle,

$$T(x) \approx T_0 + \alpha_{\text{eff}} \cdot x,$$

where $T_0 \doteq T(0)$ represents the prism thickness along the center axis.

Neglecting the small air gap between the prisms, the refracted ray by the first wedge interface propagates through an approximate axial distance of $2T(x_0)$ before reaching the second wedge interface. Its ray height is therefore

$$x_2 = x_0 + 2T(x_0) \cdot u_1 = x_0 + 2(1 - n^{-1})\left(T_0 \alpha_{\text{eff}} + x_0 \alpha_{\text{eff}}^2\right).$$

The outgoing ray inclination, after refraction at the second wedge interface, denoted by $u_2$, is

$$u_2 = n(u_1 + \alpha_{\text{eff}}) - \alpha_{\text{eff}} = 2(n - 1) \cdot \alpha_{\text{eff}},$$

consistent with the first-order Taylor expansion for $g_{3x}(\Delta\phi)$ derived in Eq. (S3).

The $xz$-trajectory of the outgoing ray can thus be expressed as

$$\begin{aligned} x_3(z) &= x_2 + u_2\left(z - T(x_0)\right) \\ &= x_0 + 2(1 - n^{-1})\left(T_0 \alpha_{\text{eff}} + x_0 \alpha_{\text{eff}}^2\right) + 2(n - 1)\alpha_{\text{eff}} \cdot (z - T_0 - \alpha_{\text{eff}} \cdot x_0) \\ &= x_0 + 2(n - 1)\left(z - T_0 + \frac{T_0}{n}\right) \cdot \alpha_{\text{eff}} - \frac{2(n - 1)^2}{n} x_0 \cdot \alpha_{\text{eff}}^2. \end{aligned} \tag{S5}$$

Substituting $\alpha_{\text{eff}} = \alpha \cdot \cos\left(\frac{\Delta\phi}{2}\right)$, we find that the first-order dependence of $x_3(z)$ on the prism rotation vanishes at

$$z^* = T_0\left(1 - \frac{1}{n}\right). \tag{S6}$$

At this axial position, the ray height equals

$$x_3(z^*) = x_0 - \frac{2(n - 1)^2}{n} x_0 \cdot \alpha_{\text{eff}}^2 = x_0 + O(\alpha_{\text{eff}}^2). \tag{S7}$$

Therefore, the outgoing rays corresponding to different prism rotation angles intersect at approximately the same point, $(z^*, x_0)$, with residual ray-height variations of second order in $\alpha_{\mathrm{eff}}$. This establishes the existence of a quasi-stationary pivot point under the paraxial approximation.

#### 2. Validation of the quasi-stationary pivot point by ZEMAX ray tracing

To assess the quasi-stationary pivot-point approximation derived above, ZEMAX ray tracing was performed for a Risley prism pair with inter-prism air gaps of 0 and 3 mm. Both prisms were modeled using N-BK7 glass with a refractive index of $n = 1.522242$ at 488 nm. Each prism had a wedge angle of $\alpha = 3.88°$, and a center thickness of $T_0 = 1.6$ mm. Ten scan positions were simulated with the two prisms counter-rotating through equal angles from $0°$ to $180°$ in $20°$ increments. The incident ray was parallel to the optical axis, with a fixed transverse ray height of $x_{\mathrm{in}} = 2.4274826049$ mm.

In the ZEMAX analysis, the output reference plane was set at $z = 0$, perpendicular to the optical axis and passing through its intersection with the exit surface of the second prism. For each scan position, the outgoing ray height and direction cosines were recorded at this plane. In the projected *xz*-plane, the back-projected ray trajectory is given by

$$x_i(z) = x_{e,i} + \frac{g_{3x,i}}{g_{3z,i}} z. \tag{S8}$$

Here, $x_{e,i}$ denotes the outgoing ray height at the reference plane $z = 0$ for the $i$-th scan position, and $g_{3x,i}$ and $g_{3z,i}$ are the corresponding transverse and axial direction cosines, respectively. The quasi-stationary pivot point was determined by minimizing the sum of squared transverse ray-height deviations:

$$(z_P, x_P) = \underset{z,x}{\arg\min} \sum_{i=1}^{N=10} \left( x_{e,i} + \frac{g_{3x,i}}{g_{3z,i}} z - x \right)^2. \tag{S9}$$

The residual ray-height deviation for each scan position at the fitted pivot plane was then calculated as

$$r_i = x_{e,i} + \frac{g_{3x,i}}{g_{3z,i}} z_P - x_P.$$

And the spread of the back-projected rays at the fitted pivot plane was quantified by the root-mean-square (RMS) residual, $r_{\mathrm{RMS}} = \sqrt{\frac{1}{N}\sum_{i=1}^{N} {r_i}^2}$, and the maximum absolute residual, $r_{\max} = \max_i |r_i|$.

For the zero-gap pair, the fitted pivot was $(z_P, x_P) = (-1.0440, 2.4267)$ mm, with RMS and maximum residuals of 1.5092 μm and 2.2251 μm, respectively. The theoretical derivation places the axial origin at the symmetry plane of the prism pair, whereas the ZEMAX reference plane is located $T_0$ downstream. Therefore, the theoretical pivot coordinates in the ZEMAX coordinate system should be

$$\left(z_P^{\mathrm{theory}}, x_P^{\mathrm{theory}}\right) = (z^* - T_0, x_{\mathrm{in}}) = \left(-\frac{T_0}{n}, x_{\mathrm{in}}\right) = (-1.0511, 2.42748)\ \mathrm{mm}.$$

The fitted and predicted pivot positions differed by approximately 7.1 μm axially and 0.8 μm in ray height, supporting the first-order approximation.

With a 3 mm inter-prism air gap, the fitted pivot was $(-2.5362, 2.4267)$ mm, with RMS and maximum residuals of 1.5479 and 2.3862 μm, respectively. The fitted pivot height remained within approximately 0.78 μm of the incident ray height. Notably, the fitted axial coordinate became approximately 1.49 mm more negative than in the zero-gap case. Given that the ZEMAX reference plane was defined at the exit surface of the second prism, which shifted 3 mm in the positive $z$ direction upon introducing the air gap, the physical pivot position actually shifted approximately $\Delta z_{\mathrm{physical}} = 3.000 + (-2.5362 + 1.044) = +1.5078$ mm in the positive $z$ direction, close to half the introduced air gap thickness. The comparable RMS residuals demonstrate that quasi-stationary pivoting persists in the $xz$-plane despite the practical inter-prism separation.

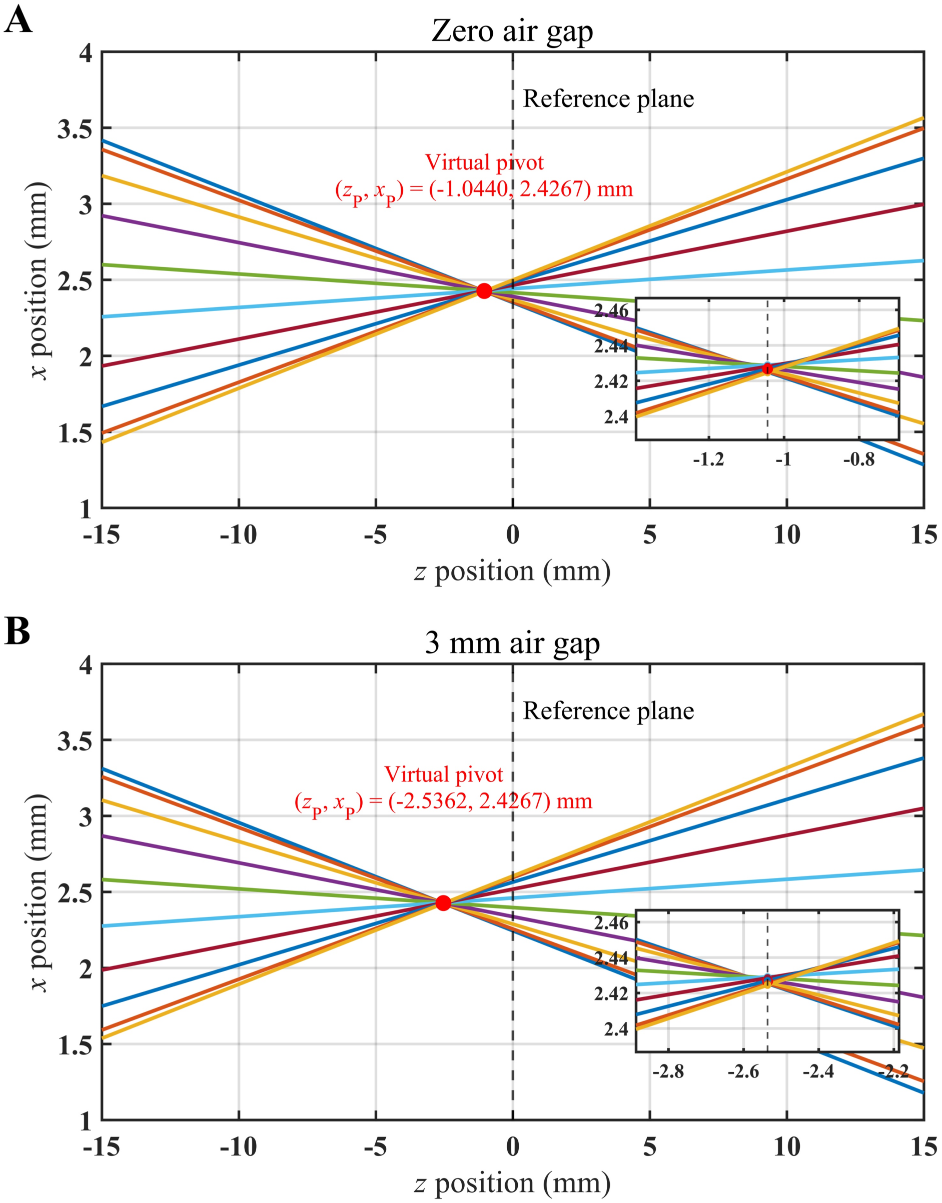


**Figure S5**. **ZEMAX validation of the quasi-stationary virtual pivot of the Risley prism pair.** (A, B) Back-projected rays for ten scan positions (i.e., sampled prism orientations) for inter-prism air gaps of 0 and 3 mm, respectively. Red markers indicate the fitted pivots, and insets show enlarged views of the ray-intersection regions. The RMS ray-height residuals were approximately 1.5092 μm in (A) and approximately 1.5479 μm in (B).

### S3. ZEMAX simulations

#### 1. ZEMAX ray tracing and verification of scanning and descanning

The excitation and fluorescence collection paths were modeled in ZEMAX OpticStudio, with rays traced from O2 to O1 at 488 nm and from O1 to O2 at 525 nm, respectively (Fig. S6A). O1 and O2 were modeled as paraxial lenses with effective focal lengths of 3 and 4 mm, respectively. The Risley-prism pair consisted of two identical N-BK7 wedges, each with a wedge angle of 3.88° and a center thickness of 1.6 mm, separated by a 3-mm air gap.

Five configurations (i.e., scan positions) were evaluated, corresponding to individual-prism rotation angles of 0°, 45°, 90°, 135°, and 180°. For each configuration, the sample-side position of the central illumination point was used as the object position in the corresponding fluorescence collection model. These positions spanned approximately 435.3 µm along the scanning direction. With an object-space NA of 0.75 and a fixed intermediate image plane in O2’s focal region, the RMS and maximum two-dimensional displacements of the image centroids relative to the 90° configuration were 1.27 and 2.30 µm, respectively (Fig. S6B). These results demonstrate that the intermediate image remained approximately stationary during scanning.

**A** (i) Excitation scanning (O2→O1)

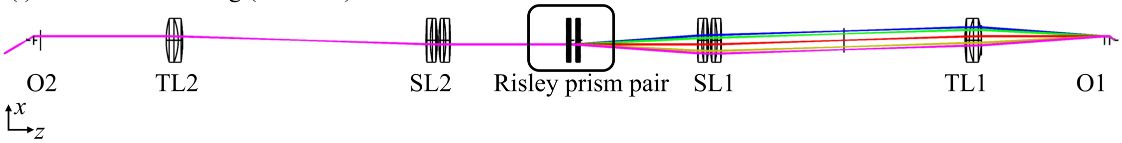



(ii) Fluorescence descanning (O1→O2)

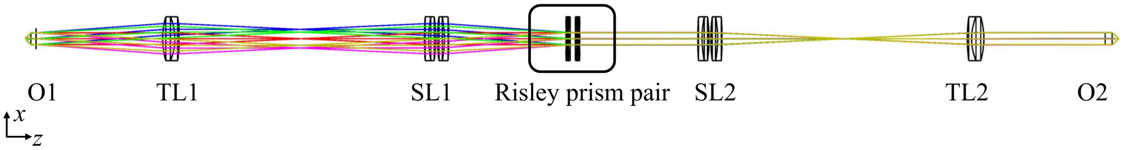



**B**

| $\Delta\phi/2$ (deg) | Object centroid *x* (mm) | Object centroid *y* (mm) | Image centroid *x* (mm) | Image centroid *y* (mm) |
| --- | --- | --- | --- | --- |
| 0 | -2.1818607469E-01 | 6.1455676966E-17 | 2.09493649E-03 | -2.47297548E-07 |
| 45 | -1.5315019074E-01 | -1.9470504486E-04 | 1.27118947E-03 | 1.25659484E-05 |
| 90 | 1.5473733151E-04 | 6.7770818666E-06 | -2.06080755E-04 | -1.04608420E-05 |
| 135 | 1.5277876742E-01 | -1.8782970122E-04 | -7.82831665E-04 | 4.62091925E-06 |
| 180 | 2.1713889564E-01 | -3.2305727953E-16 | -7.41413224E-04 | -2.42548245E-07 |

- Config 1: $\Delta\phi/2 = 0°$
- Config 2: $\Delta\phi/2 = 45°$
- Config 3: $\Delta\phi/2 = 90°$
- Config 4: $\Delta\phi/2 = 135°$
- Config 5: $\Delta\phi/2 = 180°$

**Figure S6. ZEMAX ray tracing and verification of scanning and descanning**. (A) Ray-tracing layouts illustrating (i) excitation scanning from O2 to O1 at 488 nm and (ii) fluorescence descanning from O1 to O2 at 525 nm. Colors distinguish the five prism rotation configurations. (B) Sample-side centroid coordinates ($x$ and $y$) of the scanned illumination point in model (i) and the corresponding fluorescence image centroids at the fixed intermediate image plane in O2’s focal region in model (ii).

#### 2. Comparison of geometrical image quality between refractive and reflective scanning

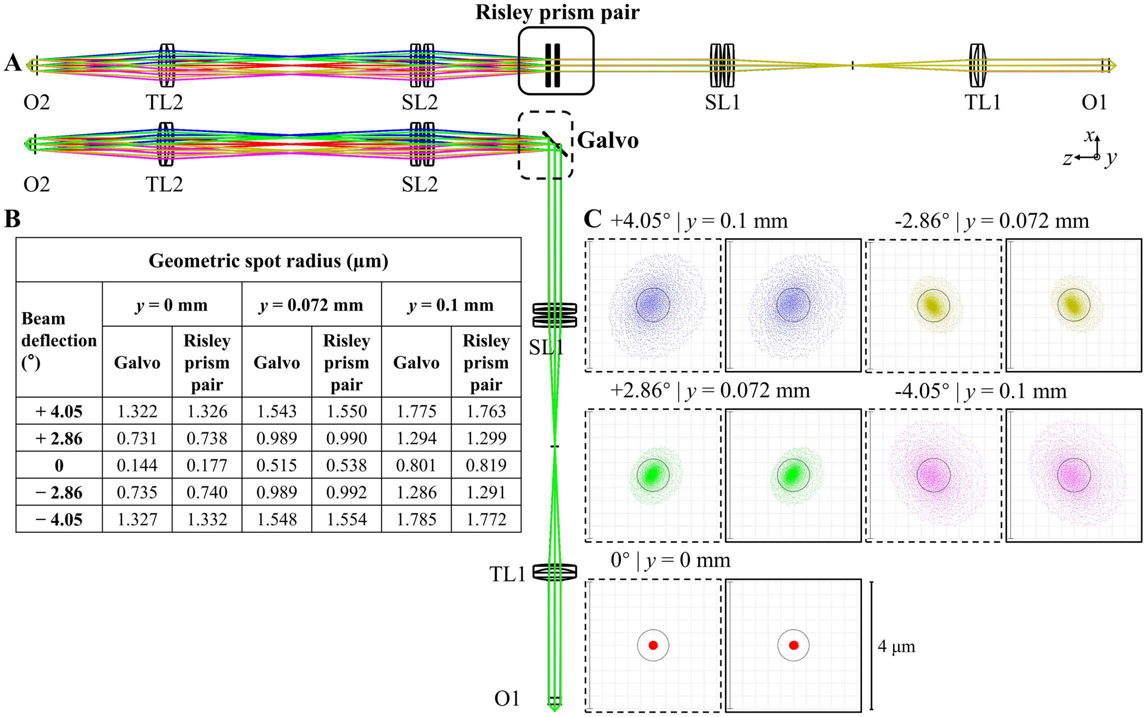



**B**

| Geometric spot radius (μm) | | | | | | |
|---|---|---|---|---|---|---|
| **Beam deflection (°)** | **$y$ = 0 mm** | | **$y$ = 0.072 mm** | | **$y$ = 0.1 mm** | |
| | **Galvo** | **Risley prism pair** | **Galvo** | **Risley prism pair** | **Galvo** | **Risley prism pair** |
| **+ 4.05** | 1.322 | 1.326 | 1.543 | 1.550 | 1.775 | 1.763 |
| **+ 2.86** | 0.731 | 0.738 | 0.989 | 0.990 | 1.294 | 1.299 |
| **0** | 0.144 | 0.177 | 0.515 | 0.538 | 0.801 | 0.819 |
| **− 2.86** | 0.735 | 0.740 | 0.989 | 0.992 | 1.286 | 1.291 |
| **− 4.05** | 1.327 | 1.332 | 1.548 | 1.554 | 1.785 | 1.772 |

**Figure S7. Comparison of geometrical image quality between galvanometer- and Risley-prism-based scanning**. (A) ZEMAX layouts of the two scanning configurations for fluorescence collection, with rays traced from O1 to O2 along the positive $z$-direction. (B) Geometric spot radii for five matched beam deflection angles and three transverse field positions. (C) Representative paired spot diagrams at 525 nm. Dashed and solid frames denote the galvanometer and Risley-prism configurations, respectively. The black circle in each spot diagram represents the Airy disk, with a radius of approximately 0.5175 μm.

To assess the influence of refractive beam steering on imaging performance, we compared a Risley prism pair with an ideal galvanometer at five matched beam deflection angles (+4.05°, +2.86°, 0°, −2.86°, and −4.05°) and three transverse offsets (0, 0.072, and 0.100 mm). Geometric spot radii were calculated at 525 nm at the fixed O2 image plane (Fig. S7). For both designs, the GEO radius increased from 0.144–0.177 μm at zero beam deflection and zero transverse offset to 1.763–1.785 μm at ±4.05° and a transverse offset of 0.100 mm. The maximum absolute difference between the two designs across all 15 matched conditions was 0.033 μm. Figure S7B summarizes the geometric spot radii for all 15 matched conditions. Given the close agreement between the two designs, Fig. S7C shows five representative pairs of spot diagrams spanning the center and both ends of the scan. These results indicate that the Risley-prism scanner provides geometrical image quality comparable to that of galvanometric scanning under the simulated conditions.

#### S4. Scan-position mapping and spatial resampling

With the virtual pivot plane of the Risley-prism pair positioned conjugate to the pupil plane of O1, and under the paraxial approximation, the output direction cosine derived in Supplementary Note S1 gives the sample-space lateral displacement:

$$x_i \approx \mathrm{M} \times f_{\mathrm{O1}} \times g_{3x}(\Delta\phi_i) = M f_{\mathrm{O1}} \big(\beta - \mathcal{L}(\pi + \Delta\phi_i)\big) \cos\left(\frac{\Delta\phi_i}{2}\right) \sin\alpha. \tag{S10}$$

Here, $\Delta\phi_i$ is the relative prism azimuth corresponding to the *i*-th frame, $M$ is the angular magnification of the relay optics between the prism pair and the pupil of O1, and $f_{\mathrm{O1}}$ is the effective focal length of O1. With $\mathrm{M} \approx 1$, $f_{\mathrm{O1}} = 3$ mm, $n = 1.522242$, and $\alpha = 3.88^\circ$, the model predicts a peak-to-peak scanning range of approximately $425.7\ \mu\mathrm{m}$ over an individual-prism rotation of $0 \leq \Delta\phi_i/2 \leq \pi$. The analytical and ZEMAX-predicted scan trajectories were compared at 37 scan positions, corresponding to individual-prism rotation angles $\Delta\phi_i/2$ from 0° to 180° in 5° increments. After converting both trajectories to the same units and aligning their scan-axis directions, the positional discrepancy at each scan position was calculated. Across the 37 paired positions, the RMS, mean absolute, and maximum absolute positional discrepancies were 3.36, 2.87, and 5.79 μm, respectively (Fig. S8). The corresponding peak-to-peak scan ranges predicted by the analytical model and ZEMAX were 425.7 and 435.3 μm, respectively.

The prism rotation angle corresponding to each acquired frame was estimated from the nominal camera trigger time and the prescribed motor-motion profile, including acceleration and deceleration. Each frame was then assigned its sample-space coordinate according to Eq. (S10), with the sign adjusted to the reconstruction coordinate convention. The forward and reverse scan branches were processed separately. Within each branch, the frames were ordered by their calculated scan positions and linearly interpolated onto 1440 uniformly spaced positions spanning the corresponding scan range. The resampled image stack was then deskewed in MATLAB using an affine transformation based on the 37° inclination of the oblique illumination plane, accounting for the branch-specific spatial sampling interval. The resulting Cartesian volume was reconstructed with an isotropic voxel spacing of approximately 0.361 µm, calculated from the 6.5-µm camera pixel size and an overall magnification of 18×.

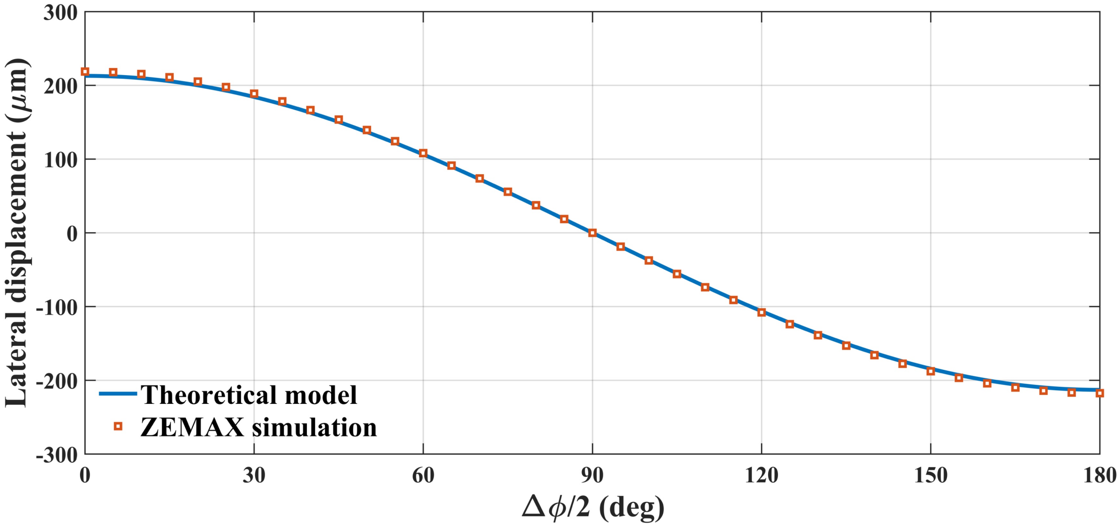


**Figure S8. Comparison of the analytical and ZEMAX-predicted scan trajectories.** The blue curve represents the analytical prediction, while orange squares show ZEMAX results at 37 scan positions corresponding to individual-prism rotation angles from 0° to 180° in 5° increments.

Figure S9 compares reconstructions of the same fluorescent-bead dataset without and with scan-coordinate correction. Assuming uniform spatial spacing between successive frames resulted in pronounced bead elongation along the scan axis near both scan extrema (Fig. S9A). Resampling (i.e., interpolating) the frames onto a uniform spatial grid using the analytically calculated scan coordinates visibly reduced this distortion (Fig. S9B).

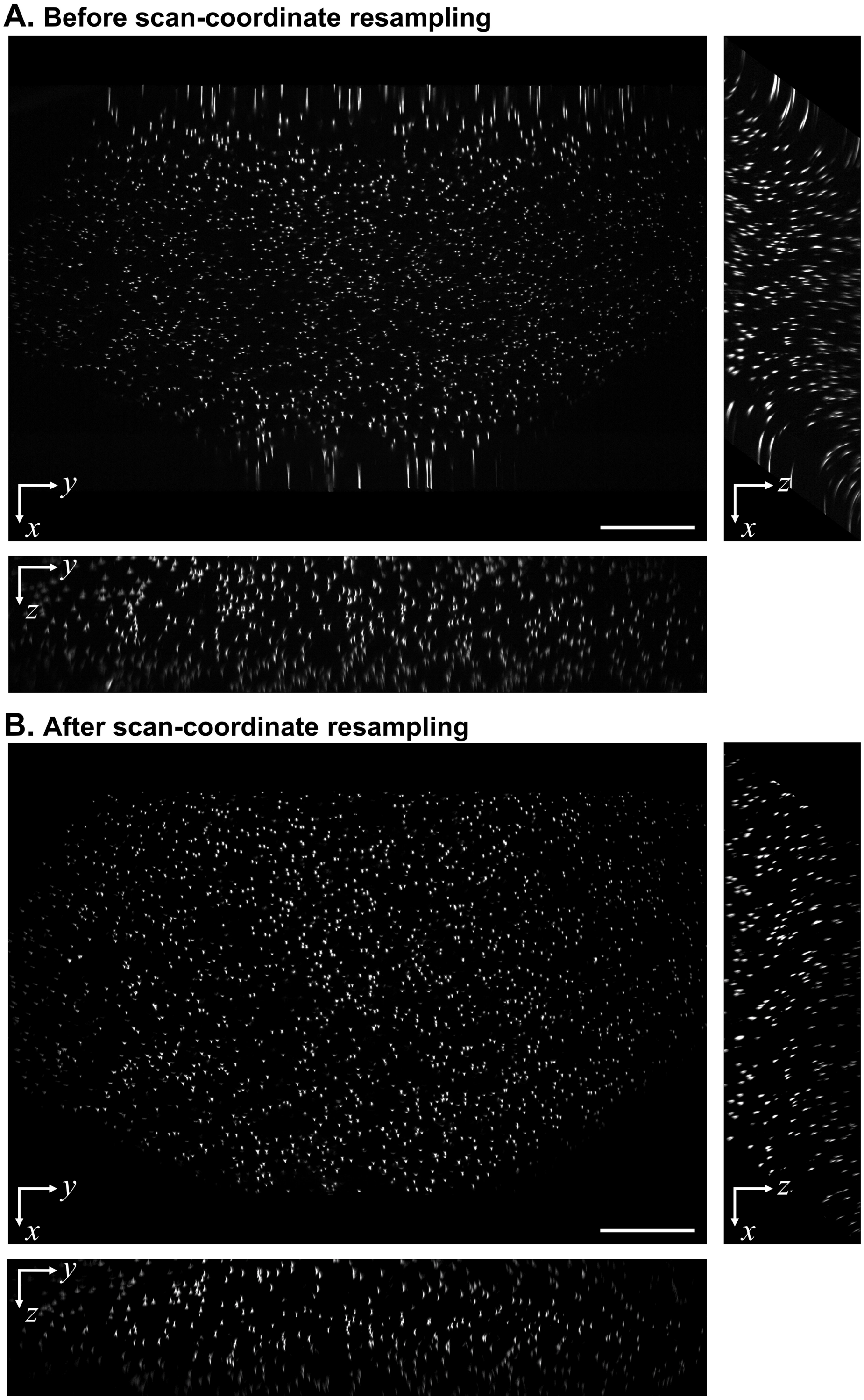


**Figure S9. Effect of scan-coordinate resampling on fluorescent-bead reconstruction.** Orthogonal maximum-intensity projections (MIPs) of the same fluorescent-bead dataset reconstructed (A) assuming uniform spatial spacing between successive frames along the scan axis and (B) after interpolating onto a uniform spatial grid using the analytically calculated scan coordinates. Scan-coordinate correction reduced the apparent bead elongation near both ends of the scanning range. Scale bars: 100 μm.

### II. Supplementary Figures

#### 1. Additional PSF profiles at different depths

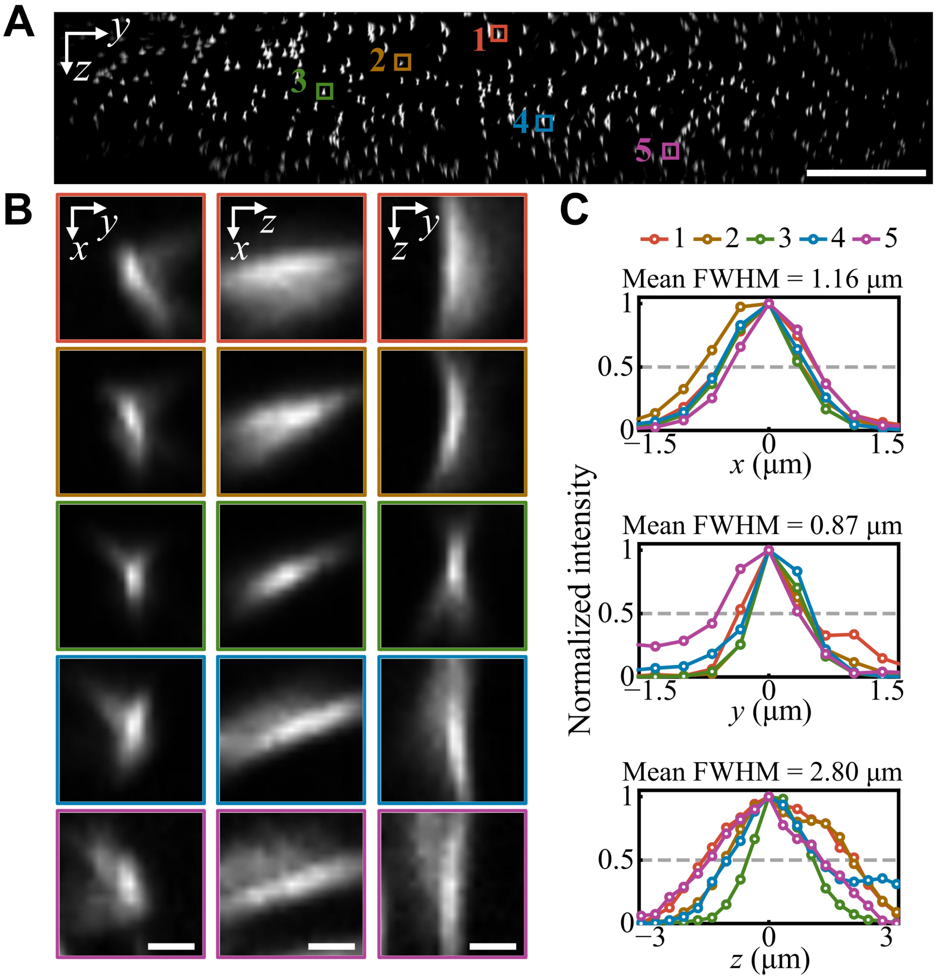


**Figure S10. Representative PSF profiles at different depths**. (A) Overview *yz* MIP showing five selected fluorescent beads near the scan center, at depths of −53.1, −31.0, −5.8, 19.5, and 45.8 μm relative to the light-sheet waist, respectively. Colored boxes indicate the bead locations, numbered 1–5. (B) Corresponding *xy*, *xz*, and *yz* MIPs (left to right) of the five beads (top to bottom), each covering approximately $6.5 \times 6.5$ $μm^2$ and centered on the bead intensity maximum. (C) Background-subtracted, peak-normalized intensity profiles of the five beads along the *x*-, *y*-, and *z*-axes, with the mean FWHM indicated above each plot. Profile distances in (C) are referenced to the respective bead intensity maxima. Dashed horizontal lines indicate half-maximum intensity. Scale bars: 100 μm (A) and 2 μm (B).

To complement the depth-dependent FWHM statistics in Fig. 3B of the main text, Fig. S10 shows five representative beads near the scan center at different imaging depths. The orthogonal maximum-intensity projections (MIPs) and normalized intensity profiles illustrate depth-dependent changes in PSF shape, particularly along the z-axis. Since the beads occupy different lateral positions, these examples provide a qualitative illustration rather than a controlled comparison at identical lateral coordinates

#### 2. Additional imaging results

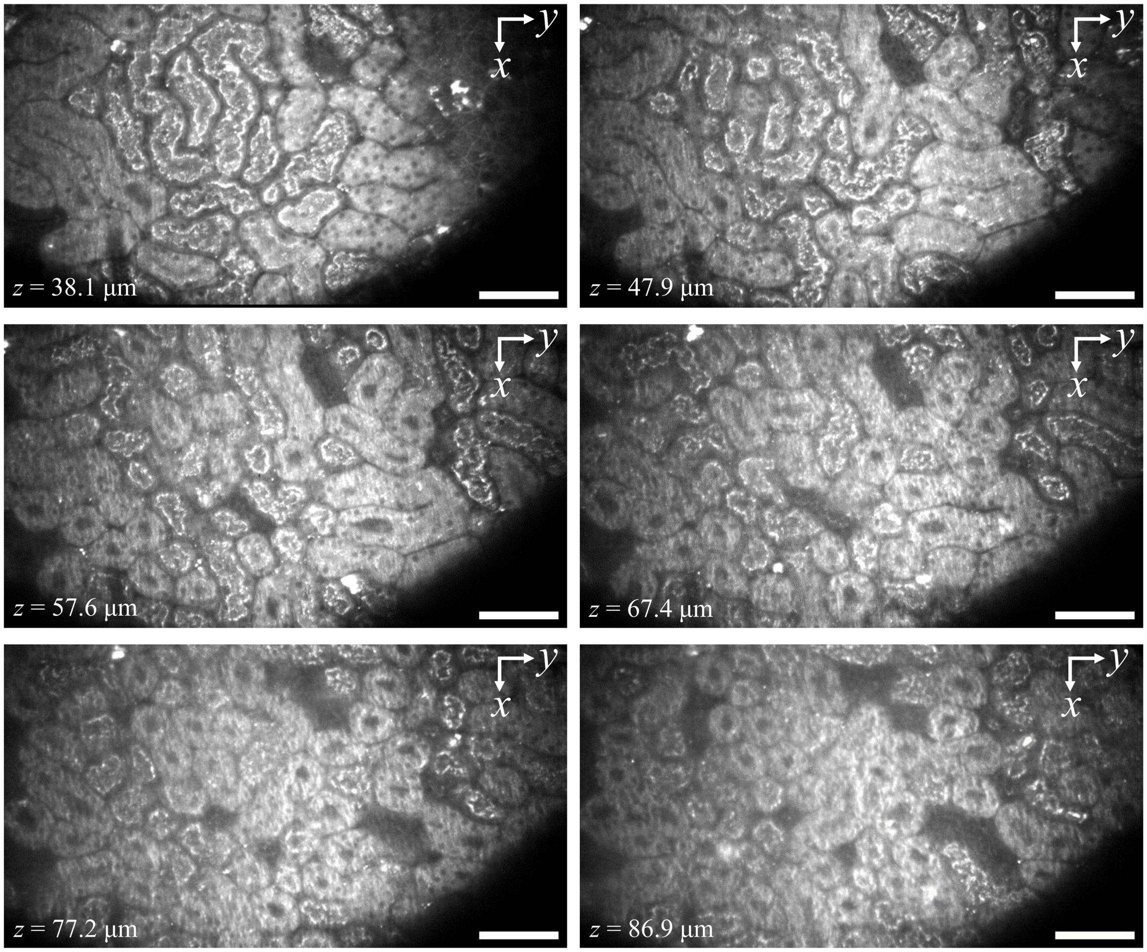


**Figure S11. Label-free imaging of mouse kidney cortex at multiple depths.** Six $xy$ sections from an additional reconstructed volume show convoluted renal tubules and their lumens at different depths. Scale bars: 100 μm.

Figure S11 complements Fig. 4B with an additional autofluorescence dataset from fresh, unstained mouse kidney cortex. At $z$ = 38.1 μm, several elongated, winding tubular profiles are visible in the upper-left part of the field. Their bright contours surround darker interiors consistent with tubular lumens. At $z$ = 47.9 and 57.6 µm, elongated profiles remain visible alongside smaller round and oval profiles. At depths of 67.4, 77.2 and 86.9 µm, the tubular boundaries are less distinct, although several rounded profiles with darker centers remain discernible, particularly on the right side of the field. The series illustrates how the apparent shape and contrast of renal tubules vary across optical sections.

### III. Supplementary Movies

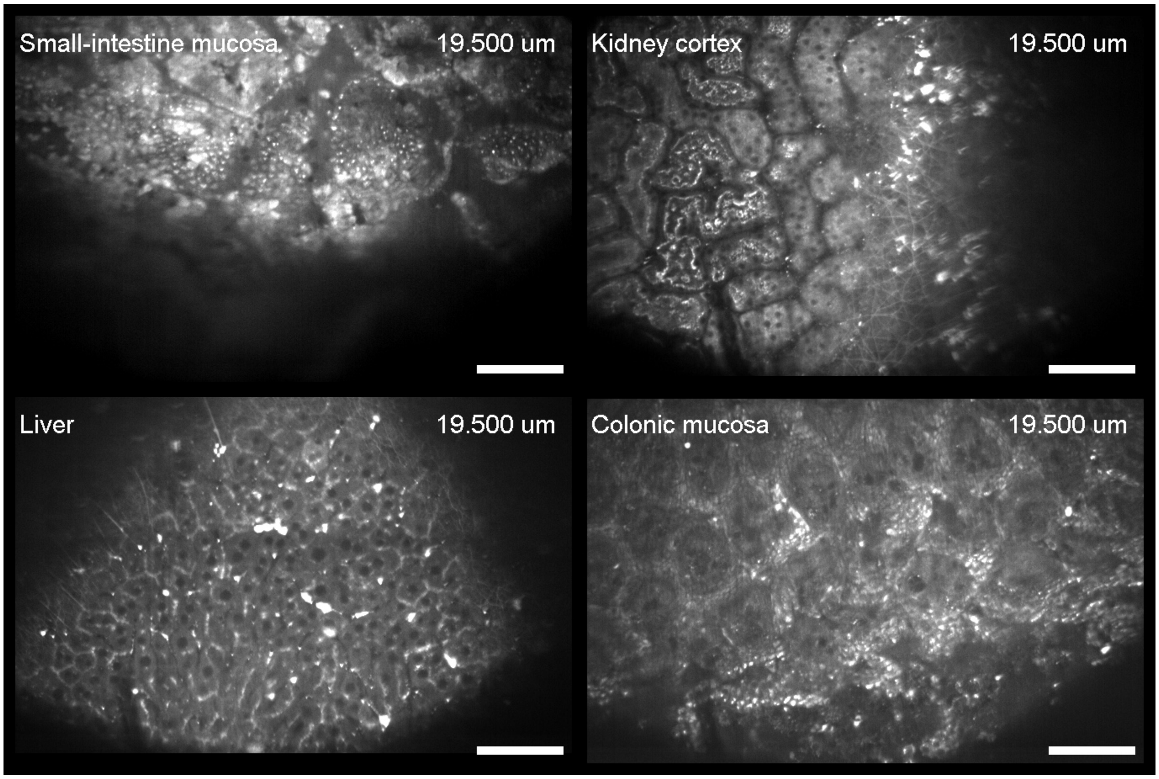


**Supplementary Movie S1. Label-free volumetric imaging of fresh mouse tissues.** Synchronized fly-throughs show successive optical sections of fresh, unstained mouse colonic mucosa, kidney cortex, liver, and small-intestinal mucosa. Accompanying still images show all four tissues at a depth of 19.5 µm. For corresponding images, see Fig. 4 in the main text. Scale bars: 100 µm.

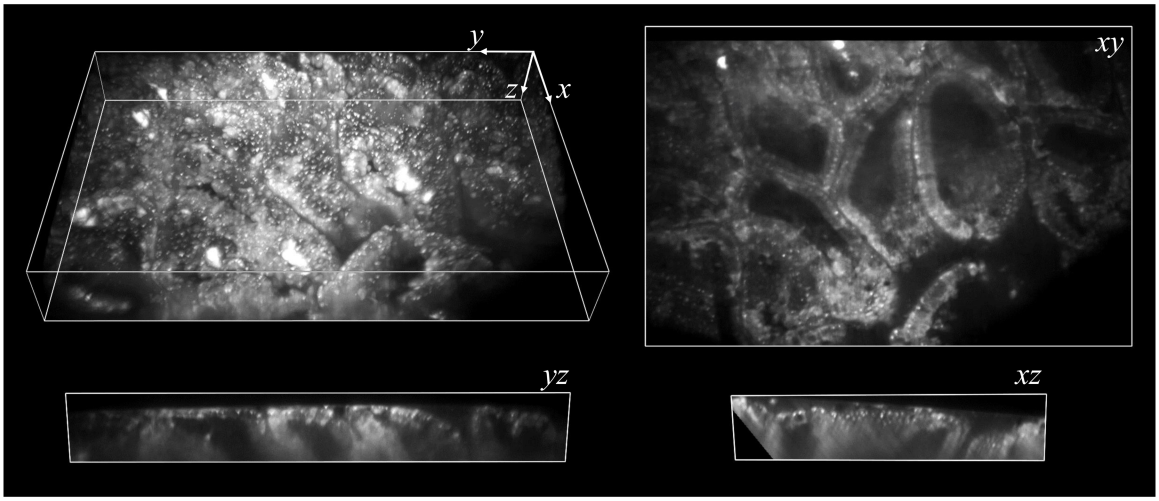


**Supplementary Movie S2. Three-dimensional autofluorescence imaging of fresh mouse small-intestinal mucosa.** The movie presents a rotating volume rendering followed by sequential sweeps through the three orthogonal planes. Accompanying still images show an oblique volume view (upper left) and representative *xy* (upper right), *yz* (lower left), and *xz* (lower right) sections.

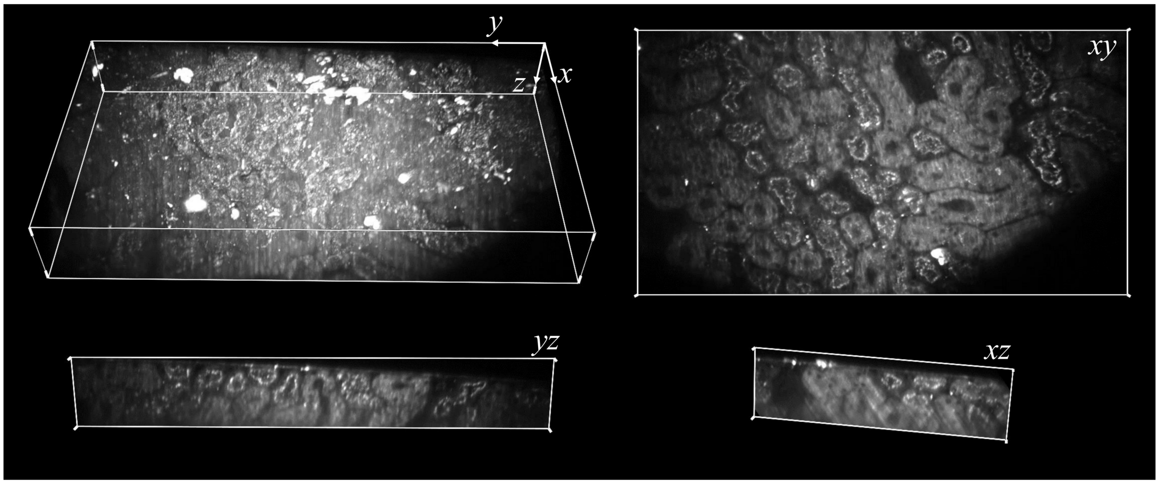


**Supplementary Movie S3. Three-dimensional autofluorescence imaging of fresh mouse kidney cortex.** The movie presents a rotating volume rendering and sequential fly-throughs along three orthogonal planes. Accompanying still images show an oblique volume view (upper left) and representative *xy* (upper right), *yz* (lower left), and *xz* (lower right) sections.

### IV. Supplementary Table

#### Table S1. Optical components and system parameters of the Risley-prism-based in-line OPM system

| Parameter | Description | Part Number (Vendor) |
| --- | --- | --- |
| **Laser** | 488 nm, 100 mW | WCP488-100FS-S (Pavilion Integration) |
| **Fiber** | Single-mode fiber; NA 0.13–0.15; mode-field diameter 3.5 ± 0.5 μm | DH-FSM450-FC-2 (Daheng Optics) |
| **Aspheric collimator** | 6.2 mm EFL aspheric collimator | AC90519-A (LBTEK) |
| **CL1** | 25 mm EFL cylindrical lens, 25.4 mm dia. | 155104 (Grand Unified Optics) |
| **CL2** | 75 mm EFL cylindrical lens, 25 mm dia. | GCL-110116 (Daheng Optics) |
| **CL3** | 50 mm EFL cylindrical lens, 25.4 mm dia. | GCL-110115 (Daheng Optics) |
| **O1** | 60×/1.2 NA water-immersion objective; EFL = 3.0 mm; WD = 0.28 mm | UPLSAPO60XW (Olympus) |
| **O2** | 50×/0.75 NA dry objective; EFL = 4.0 mm; WD = 5.2 mm | Plan Apo HR 50× (Mitutoyo) |
| **TL1, TL2** | 75 mm EFL achromatic doublet, 25.4 mm dia. | GCL-010654A (Daheng Optics) |
| **SL1, SL2** | Plössl-type lens (two 150 mm EFL achromatic doublets; 25.4 mm dia.) | GCL-010605A (Daheng Optics) |
| **Prism pair** | Two N-BK7 wedges; wedge angle 3.88°; center thickness 1.6 mm each; air gap = 3 mm | 35-736 (Edmund Optics) |
| **Rotation mounts** | Two motorized precision rotation mounts for synchronous counter-rotation | KPRM1E/M (Thorlabs) |
| **O3** | CFI Plan Apochromat Lambda 20×/0.75 NA objective; 1.0 mm WD | MRD00205 (Nikon) |
| **TL3** | (1) 50 mm EFL, F0.95<br>(2) 135 mm EFL, F2.5 | (1) SpeedMaster EF50mm F0.95<br>(2) Creator 135mm F2.5 (Zhongyi Optics) |
| **Camera** | Scientific CMOS camera | pco.edge 4.2 M CLHS (PCO) |
| **Emission filter** | Bandpass; CWL = 525 nm; FWHM = 25 nm; | FBH525-25 (Thorlabs) |
